# Shared Macroscale Cortical Hierarchical Organization and Evolutionary Divergence in Primate Structural Connectomes

**DOI:** 10.64898/2026.12.21.775698

**Authors:** Duanyang Huang, Yufan Wang, Xiaoting Lu, Tingwei Wei, Huihua Zhang, Mingkun Zhang, Dongdong Zhao, Yu Zhang, Tianzi Jiang, Lingzhong Fan, Luqi Cheng

## Abstract

Whether primate structural connectomes share a broadly similar macroscale organization remains an open question in comparative neuroscience. Here, using diffusion MRI-derived structural connectomes from five primate species (squirrel monkeys, marmosets, macaques, chimpanzees, and humans) and a newly constructed 176-parcel Squirrel Monkey Brainnetome Atlas, we reveal a shared macroscale architecture of cortical structural connectivity. The first three structural connectivity gradients consistently followed anterior–posterior, dorsal-ventral, and medial-lateral axes, with the anterior-posterior axis exhibiting the greatest cross-species similarity. Despite this common spatial organization, cortical connectivity differentiation varied across gradient dimensions, with chimpanzees and humans exhibiting the greatest eigenvalue-weighted gradient range and marmosets showing the most compact connectome manifold. Cortical geometry was associated with manifold organization, with significant relationships between geodesic distance and manifold eccentricity in squirrel monkeys, marmosets, and macaques. Structural connectivity gradients also showed recurring spatial tendencies in relation to the two allocortical origins. Furthermore, all five species exhibited regionally heterogeneous hemispheric asymmetries of the principal gradient (G1), with distinct spatial distributions and directional balance. These findings indicate that primate cortical connectivity is organized along shared macroscale spatial axes but differentiated through multiple dimensions of manifold organization and hemispheric specialization. Our study provides a multidimensional framework for understanding how common organizational principles coexist with the evolutionary diversification of primate cortical architecture.

## Introduction

The primate cerebral cortex exhibits a recognizable anatomical organization despite substantial evolutionary diversification in cortical size, morphology, areal specialization, and long-range connectivity. Understanding how common organizational principles coexist with such diversity is a central challenge in comparative neuroscience. Classical models have described cortical organization in terms of anatomically distinct areas arranged along distributed processing hierarchies (Felleman & Van Essen, 1991; Mesulam, 1998). Comparative neuroanatomical and connectomic studies have further revealed extensive similarities in major white-matter pathways and cortical connectional architecture across primates, alongside pronounced differences in cortical expansion, regional topography, and connectivity patterns (Mars et al., 2018; Van Essen et al., 2019; Eichert et al., 2020). However, comparisons of individual cortical regions or fiber pathways provide only a partial account of the distributed organization of the cerebral cortex. Whether primate structural connectomes share common principles of macroscale cortical organization, and how these principles are expressed differently across species, remains an important unresolved question.

Macroscale connectivity gradients offer a complementary perspective on cortical organization by representing continuous variations in regional connectivity profiles within a low-dimensional space (Huntenburg et al., 2018). In humans, functional connectivity gradients reveal a prominent organizational axis extending from primary sensory and motor regions toward transmodal association cortices, providing a spatial framework for understanding functional specialization and integration (Margulies et al., 2016). Structural connectivity gradients capture related but distinct dimensions of cortical organization, reflecting variations in anatomical connectivity that are associated with cortical microstructure, functional differentiation, and developmental network reorganization (Park et al., 2021; Vos de Wael et al., 2021). Recent multimodal neuroimaging has further identified a prominent anterior–posterior axis of cortical structural connectivity, distinct from the canonical sensory-to-transmodal organization of the principal functional gradient (Wang, Eichert, et al., 2025). These findings suggest that cortical organization is governed by multiple, partly complementary dimensions rather than a single hierarchical axis. While cross-species functional alignment has begun to reveal conserved and divergent functional gradient hierarchies across primates (Xu et al., 2020), whether comparable structural connectivity gradients recur across primate species, and to what extent their spatial organization is shared, remains poorly understood.

Importantly, similar macroscale gradient orientations do not necessarily imply equivalent structural connectome organization. The extent of differentiation along individual gradients and the spatial distribution of cortical regions within multidimensional connectome manifolds provide complementary descriptions of hierarchical organization. Previous studies have demonstrated that structural connectome manifolds capture developmental differentiation of cortical networks, while gradient range and dispersion offer quantitative measures of the organization of cortical connectivity profiles (Park et al., 2021; Taylor et al., 2026). Cortical geometry represents another potentially important organizing factor. Anatomical connectivity is constrained by the spatial arrangement of cortical regions and the geometry of the cortical sheet, with comparative studies revealing systematic relationships between cortical topography, connectivity distance, and large-scale network architecture (Oligschlager et al., 2019; Normand et al., 2026). Within this geometric perspective, the dual origin framework proposes that cortical differentiation follows two major trends associated with the piriform cortex (paleocortex) and hippocampus (archicortex) (Sanides, 1969; Goulas et al., 2019). Geodesic distances from these allocortical regions have been related to macroscale structural organization in humans and macaques and to the human primary functional gradient (Valk et al., 2020; Meng et al., 2022). However, whether comparable spatial relationships are expressed in structural connectivity gradients across primate species remains unclear. In addition, hemispheric asymmetry is a prominent feature of primate cortical organization, with previous studies identifying species-dependent patterns of anatomical and functional specialization (Cheng et al., 2021; Wan et al., 2022). Whether these aspects of structural connectome organization follow common patterns across primates, or exhibit distinct species-specific configurations, remains unresolved. Addressing this question requires examining gradient topography, manifold differentiation, cortical geometry, and hemispheric asymmetry within a unified comparative framework.

Such comparisons also depend on detailed, species-specific representations of cortical connectivity. Connectivity-based atlases have provided anatomically informed frameworks for reconstructing structural connectomes in humans and several nonhuman primate species (Fan et al., 2016; Tian et al., 2022; Lu et al., 2024; Wang, Cheng, et al., 2025). However, comparable resources remain unevenly developed across the primate order. The squirrel monkey (*Saimiri sciureus*), a New World primate with a distinctive cortical morphology and connectional organization, offers an important comparative reference alongside the marmoset. Existing squirrel monkey MRI and MRI–histology atlases have established valuable anatomical reference systems (Schilling et al., 2017; 2019), but a fine-grained, connectivity-based parcellation suitable for whole-brain structural connectome analysis has remained lacking. Incorporating this species into a broader comparative framework provides an opportunity to examine macroscale connectivity organization across a wider range of primate lineages.

Here, we constructed a connectivity-based Squirrel Monkey Brainnetome Atlas and systematically examined the macroscale organization of cortical structural connectivity across five primate species: squirrel monkeys, marmosets, macaques, chimpanzees, and humans. Using diffusion MRI-derived structural connectomes and species-specific cortical parcellations, we independently estimated the principal structural connectivity gradients within each species and compared their spatial organization and multidimensional differentiation. We further quantified gradient range and manifold dispersion, examined the relationship between cortical geodesic distance and connectome manifold organization, assessed the spatial correspondence of the first three structural connectivity gradients with archicortex and paleocortex distances, and characterized regional hemispheric asymmetry of the principal gradient.

Our findings reveal broadly shared spatial axes of cortical structural connectivity alongside distinct patterns of manifold differentiation and hemispheric specialization across species. By integrating these complementary dimensions of cortical organization, this study provides a comparative perspective on how common macroscale structural connectivity principles coexist with the diversification of primate cortical network architecture.

## Results

### Construction of the Connectivity-based Squirrel Monkey Brainnetome Atlas

Using the data-driven connectivity-based parcellation framework modified from our previous studies (Fan et al., 2016; Wang et al., 2018; Cheng et al., 2021; Wang, Cheng, et al., 2025), we constructed the Squirrel Monkey Brainnetome Atlas, a fine-grained whole-brain atlas of the squirrel monkey (*Saimiri sciureus*) based on structural connectivity. Following the atlas-construction workflow outlined in Fig. 1A, the whole brain was first delineated into 22 initial regions of interest (ROIs) in each hemisphere, including 15 cortical and 7 subcortical regions (Fig. 2A). Each initial ROI was subdivided according to the structural connectivity profiles derived from probabilistic tractography in 15 squirrel monkeys using the connectivity-based parcellation scheme. The resulting atlas contained 65 cortical and 23 subcortical regions per hemisphere, yielding 176 regions in total (130 cortical and 46 subcortical parcels; Fig. 2B). The resulting parcels maintained the overall anatomical organization of the initial ROIs while providing finer connectivity-based representations of cortical and subcortical territories. For surface-based visualization and analyses, cortical parcels were projected from volumetric space onto reconstructed cortical surfaces (Fig. 2C) (Marcus et al., 2011; Roumazeilles et al., 2022).

**Fig. 1.**
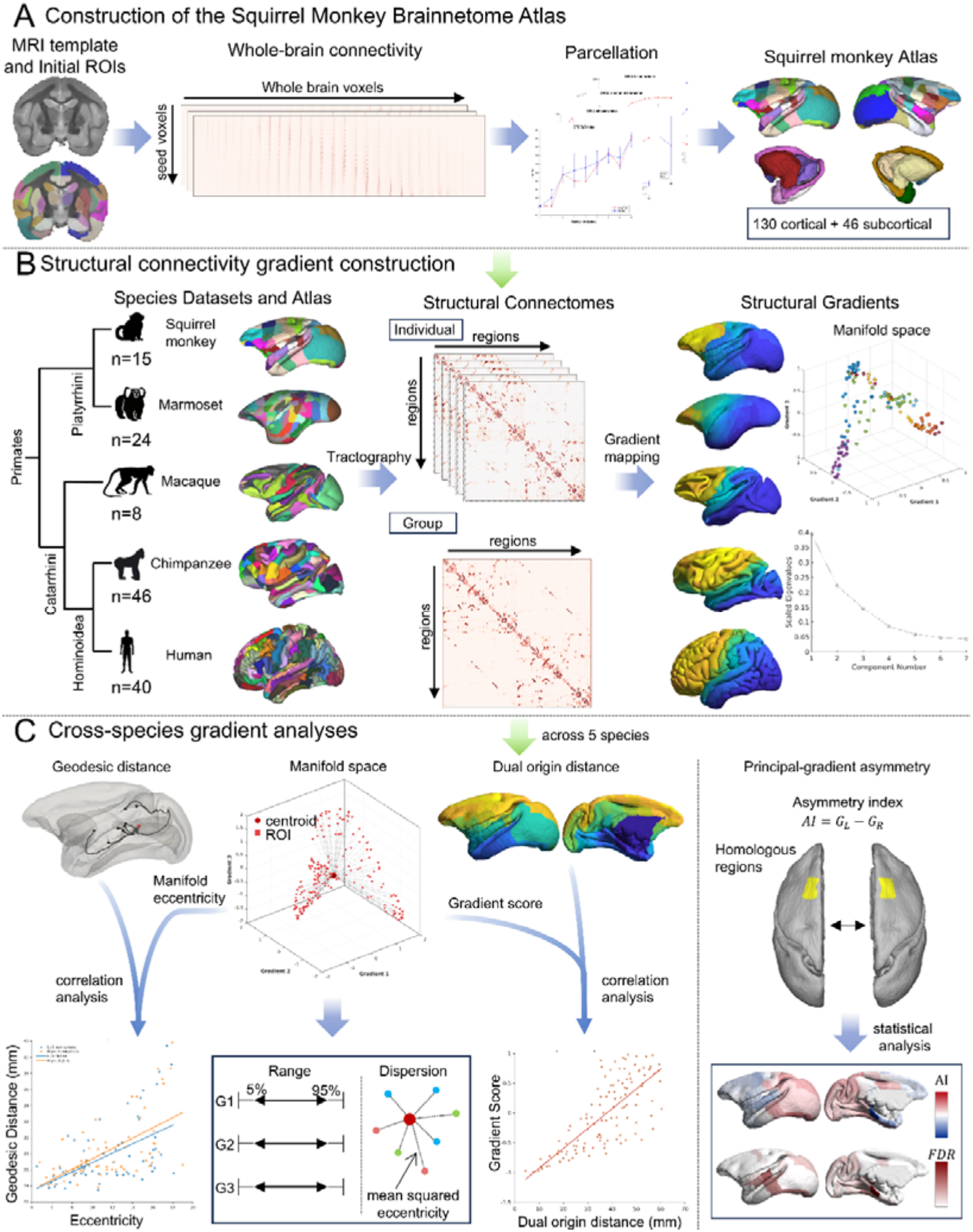
Workflow for atlas construction and cross-species gradient analysis. (A) Twenty-two initial anatomical regions of interest (ROIs) per hemisphere were characterized using voxel-wise connectivity profiles and connectivity-based parcellation, yielding a 176-region atlas with 130 cortical and 46 subcortical parcels. (B) Species-specific cortical parcellations were used to generate structural connectomes for gradient analysis, and structural connectivity gradients were independently estimated within each species. For squirrel monkeys, the 130 cortical parcels of the whole-brain atlas were used in these analyses. (C) Cross-species analyses comprised gradient range and dispersion, associations of geodesic distance with manifold eccentricity and of dual origin (archicortex and paleocortex) distances with gradient scores (G1–G3), and G1 asymmetry.

**Fig. 2.**
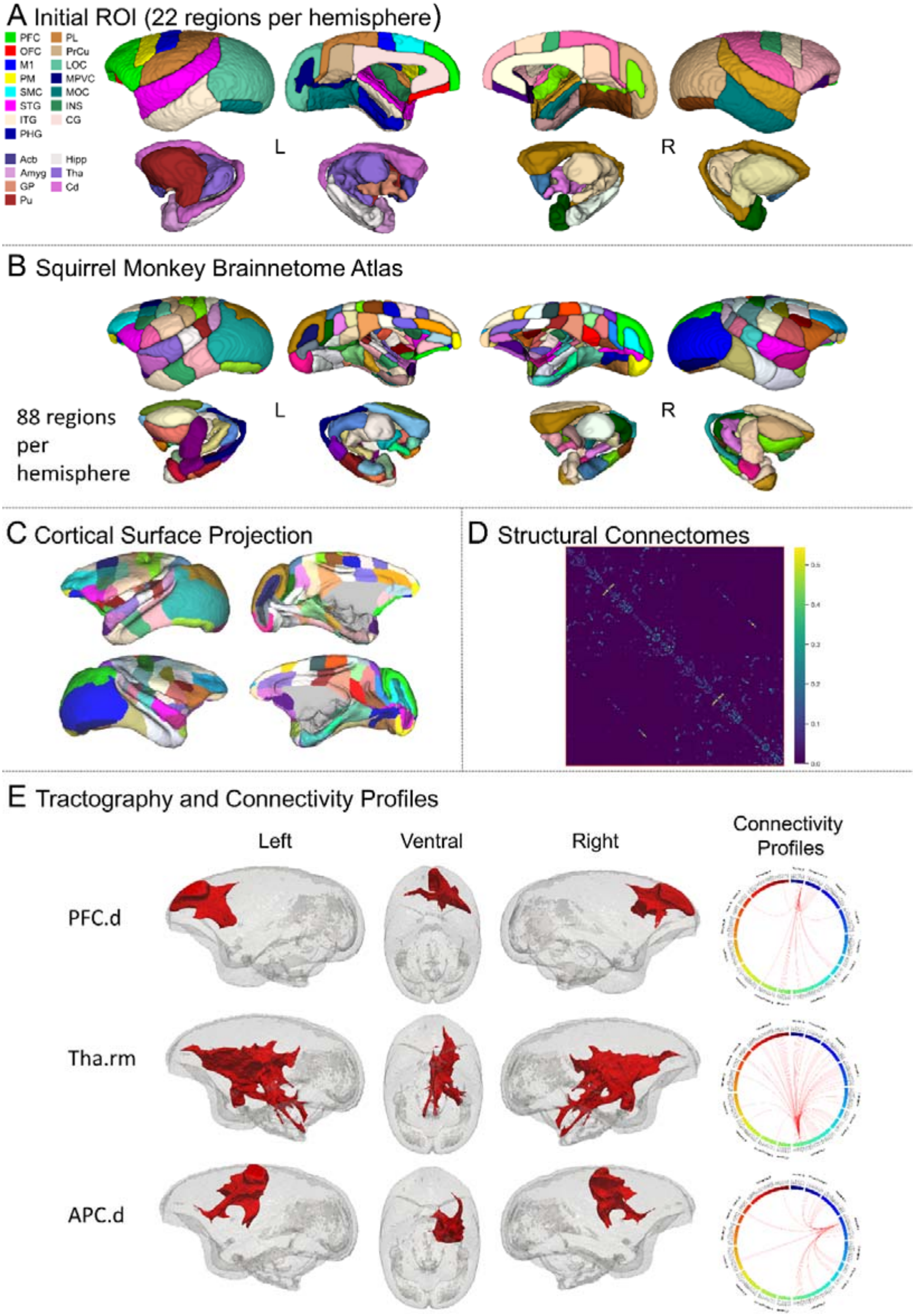
Construction of the connectivity-based Squirrel Monkey Brainnetome Atlas. (A) Twenty-two initial anatomical ROIs per hemisphere defined in the VALiDATe29 template. (B) The Squirrel Monkey Brainnetome Atlas. It comprises 176 regions, including 130 cortical and 46 subcortical regions, with 88 regions per hemisphere. (C) Surface representation of the cortical parcels. (D) Group-average structural connectome. (E) Voxel-wise tractography maps for three representative regions in left, ventral, and right views (left three columns), and their corresponding region-wise connectivity profiles (right column).

Based on the resulting atlas, we constructed the group-average structural connectome, which showed heterogeneous connectivity patterns across regions (Fig. 2D). Voxel-wise tractography maps and region-wise connectivity profiles were further generated for each parcel to characterize its structural connectivity pattern, with three representative parcels shown in Fig. 2E. The robustness of the parcellation was further evaluated in terms of parcellation stability, inter-individual consistency, interhemispheric correspondence, and spatial continuity (Supplementary Figs. S1–S22). Together, these results established a fine-grained, connectivity-based parcellation of the squirrel monkey brain that provided the anatomical basis for subsequent five-species comparisons of structural connectivity gradients.

### Shared macroscale organization of structural connectivity gradients across primates

Structural connectivity gradients were independently estimated for squirrel monkeys, marmosets, macaques, chimpanzees, and humans using species-specific cortical connectomes. The resulting low-dimensional embeddings represented the organization of regional structural connectivity profiles, with cortical regions distributed within a three-dimensional structural connectome manifold defined by the first three gradients. Across the five primate species, the first three group-level structural connectivity gradients showed broadly recurring large-scale spatial organizations (Fig. 3). G1 represented the dominant anterior–posterior axis of structural connectivity variation, extending from posterior occipital territories toward anterior frontal cortex. G2 captured a dorsal–ventral axis, extending from ventral temporal and frontal territories toward dorsal frontal and parietal territories. G3 primarily reflected a medial–lateral axis, separating medial cortical territories from the lateral cortical surface. These three gradient axes showed broadly similar spatial organizations across species, with G1 showing the highest degree of cross-species similarity and G2 and G3 exhibiting subtle species differences. The regional expression of G3 also varied across species: high values were distributed more dorsally, particularly in parietal regions, in humans; squirrel monkeys and marmosets showed relatively greater anterior/ventral expression, whereas macaques and chimpanzees showed a more lateral temporal distribution. At the individual level, these broad spatial organizations of the gradients were also retained after alignment to the corresponding species-specific group references. Across subjects within each species, the leading structural connectivity gradients showed broadly consistent cortical distributions, indicating that the group-level organization was consistently expressed at the individual level.

**Fig. 3.**
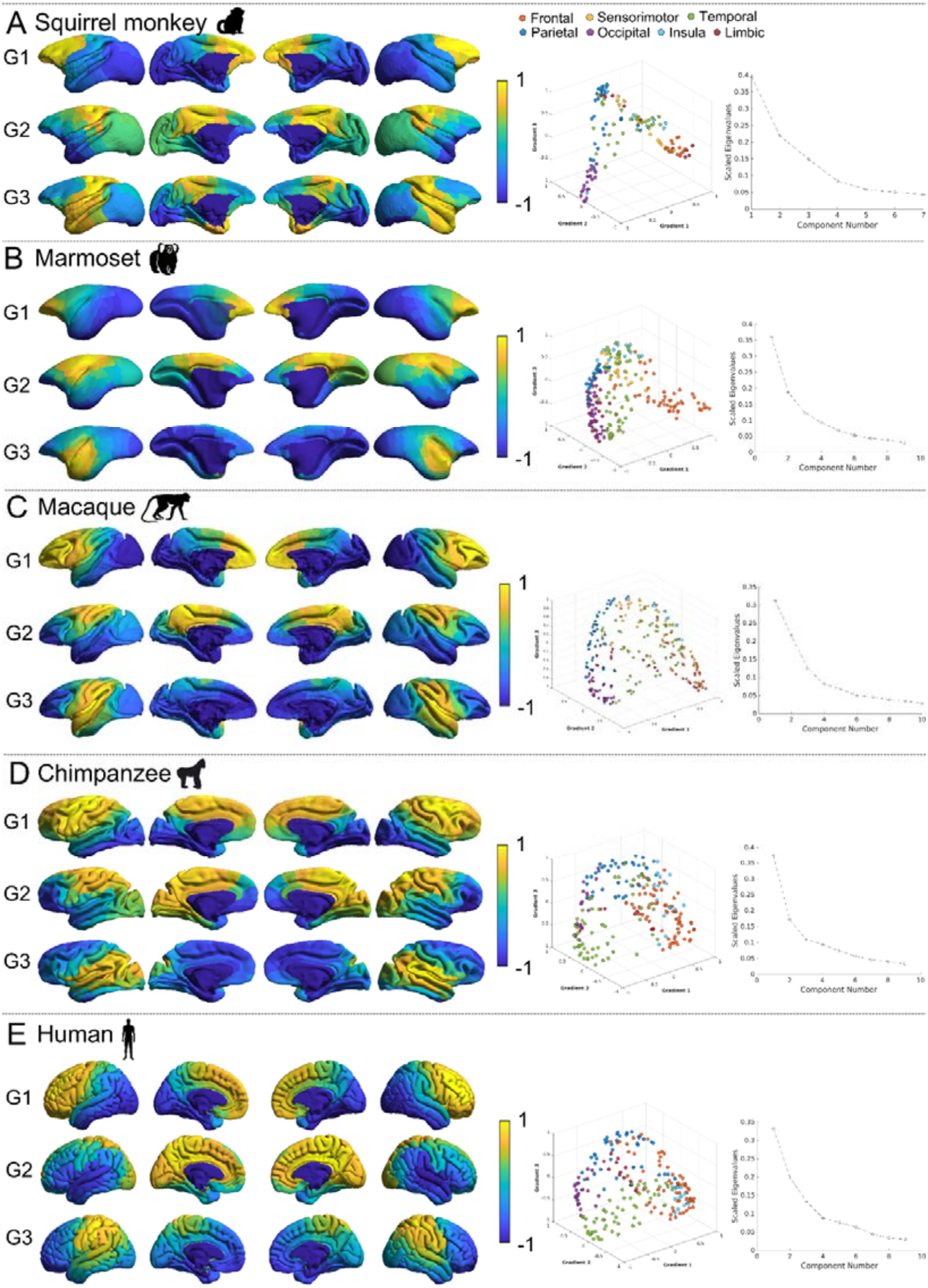
Group-level cortical structural connectivity gradients across five primate species. The left panels show G1–G3 for each species. The middle panels show the structural connectome manifold defined by G1–G3, with each point representing one cortical region. The right panels show the ranked eigenvalues of the gradient components. Gradient values were standardized and rescaled to [−1, 1] for visualization.

When represented in the three-dimensional structural connectome manifold defined by the first three structural connectivity gradients (G1–G3), regions formed continuous and partially overlapping distributions across species (Fig. 3, middle column), indicating gradual variation in structural connectivity profiles across the cortex. The manifold organization showed broadly similar large-scale spatial arrangements of major cortical territories, with sensorimotor, limbic, and association-related regions occupying distinct but partially overlapping positions within the low-dimensional space. The eigenvalue distributions further demonstrated that G1 consistently accounted for the largest proportion of variance, followed by G2 and G3. The relative contribution of G1 varied across species, accounting for 39.65% in squirrel monkeys, 36.09% in marmosets, 31.32% in macaques, 37.50% in chimpanzees, and 33.31% in humans. Across the five species, the first three gradients collectively accounted for 65.24–76.39% of the variance, with an average contribution of approximately 68.25%, supporting these gradients as principal axes for characterizing species-specific structural connectome organization (Fig. 3, right column).

### Cross-species Variation in Structural Connectivity Gradient Range and Dispersion

To characterize cross-species variation in cortical differentiation within the low-dimensional structural connectivity gradient space, we compared gradient range and gradient dispersion across the five species (Fig. 1C). Across species, G1–G3 gradient ranges showed component-specific patterns of variation rather than a uniform species ordering across gradient axes (Fig. 4A). For the principal gradient (G1), chimpanzees exhibited the largest gradient range (1.861 ± 0.005, mean ± SEM), followed by squirrel monkeys (1.831 ± 0.011) and humans (1.813 ± 0.006), whereas marmosets (1.736 ± 0.014) and macaques (1.797 ± 0.026) showed lower values. After false discovery rate (FDR) correction, chimpanzees showed a significantly greater G1 range than humans and marmosets. Squirrel monkeys and humans also showed a greater G1 range than marmosets. The G2 range showed a different pattern, with humans exhibiting the largest value (1.800 ± 0.007). After correction, humans exhibited a significantly greater G2 range than all nonhuman primate species, and both macaques and chimpanzees showed a greater G2 range than marmosets. For G3, marmosets, chimpanzees, and humans exhibited greater gradient ranges than squirrel monkeys after FDR correction. Macaques displayed no significant difference from the other species. We next combined the three component ranges using weights derived from their corresponding eigenvalues (Fig. 4B). The weighted gradient range was highest in chimpanzees (1.777 ± 0.005) and humans (1.771 ± 0.004), with no significant difference between these two species (Fig. 4B). Chimpanzees, humans, and squirrel monkeys (1.750 ± 0.013) all showed greater weighted gradient ranges than marmosets (1.691 ± 0.010), whereas macaques (1.735 ± 0.021) did not differ significantly from the other species.

**Fig. 4.**
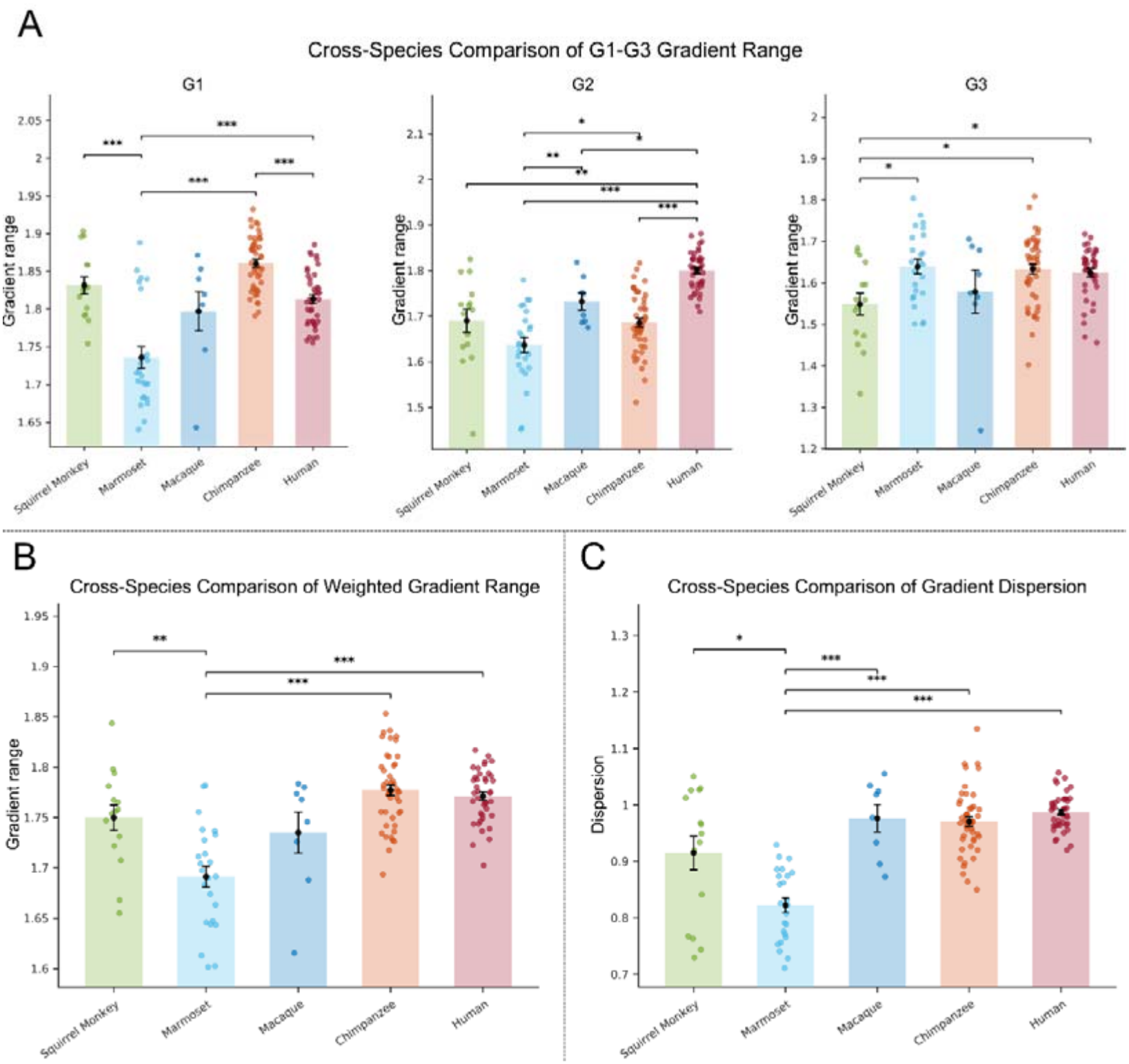
Structural connectivity gradient range and dispersion across five primate species. (A) Gradient range is shown separately for G1, G2, and G3, representing the extent of cortical differentiation along each gradient axis. (B) Eigenvalue-weighted gradient range summarizes the integrated contribution of the first three gradients while accounting for their relative variance explained. (C) Gradient dispersion quantifies the distribution of cortical regions within the three-dimensional G1–G3 structural connectome manifold. Bars represent species means, points represent individual subjects, and error bars indicate the standard error of the mean (SEM). Pairwise species comparisons were performed using two-sided Welch’s t-tests, with resulting *p* values corrected using the Benjamini–Hochberg false discovery rate (FDR) procedure. \**p_FDR_*<0.05, \*\**p_FDR_*<0.01 and \*\*\**p_FDR_*<0.001.

To characterize the global differentiation of the structural connectome in the three-dimensional manifold defined by G1–G3 (Fig. 4C), we assessed gradient dispersion. Dispersion was highest in humans (0.987 ± 0.005), macaques (0.976 ± 0.024), and chimpanzees (0.971 ± 0.009), intermediate in squirrel monkeys (0.915 ± 0.030), and lowest in marmosets (0.822 ± 0.013). After FDR correction, marmosets showed significantly lower dispersion than all four other species, whereas no significant differences were observed among the remaining four species, indicating a more compact distribution of cortical parcels within the three-dimensional manifold in marmosets.

### Spatial embedding of structural connectome manifold organization across primates

To investigate the relationship between cortical geometry and structural connectome manifold organization, we next examined the association between cortical geodesic distance and manifold eccentricity (Fig. 1C). Cortical geodesic distance represents each region’s average surface distance to the remaining cortical regions, whereas manifold eccentricity represents its Euclidean distance from the centroid of the corresponding species-specific group-level structural connectome manifold. Positive correlations were observed in both hemispheres of all five species (Fig. 5), with greater geodesic separation associated with more peripheral positions in the structural connectome manifold. Marmosets had the largest correlation coefficients, with significant associations in both hemispheres after spatial permutation testing (left: *ρ*=0.710, *p_FDR_*=0.001; right: *ρ*=0.760, *p_FDR_*=0.005). Squirrel monkeys also showed positive correlations bilaterally, and both associations remained significant after correction (left: *ρ*=0.548, *p_FDR_*=0.014; right: *ρ*=0.606, *p_FDR_*=0.014). Positive associations were also observed in macaques (left: *ρ*=0.641, *p_FDR_*=0.014; right: *ρ*=0.634, *p_FDR_*=0.014), with both hemispheres showing significant associations after correction.

**Fig. 5.**
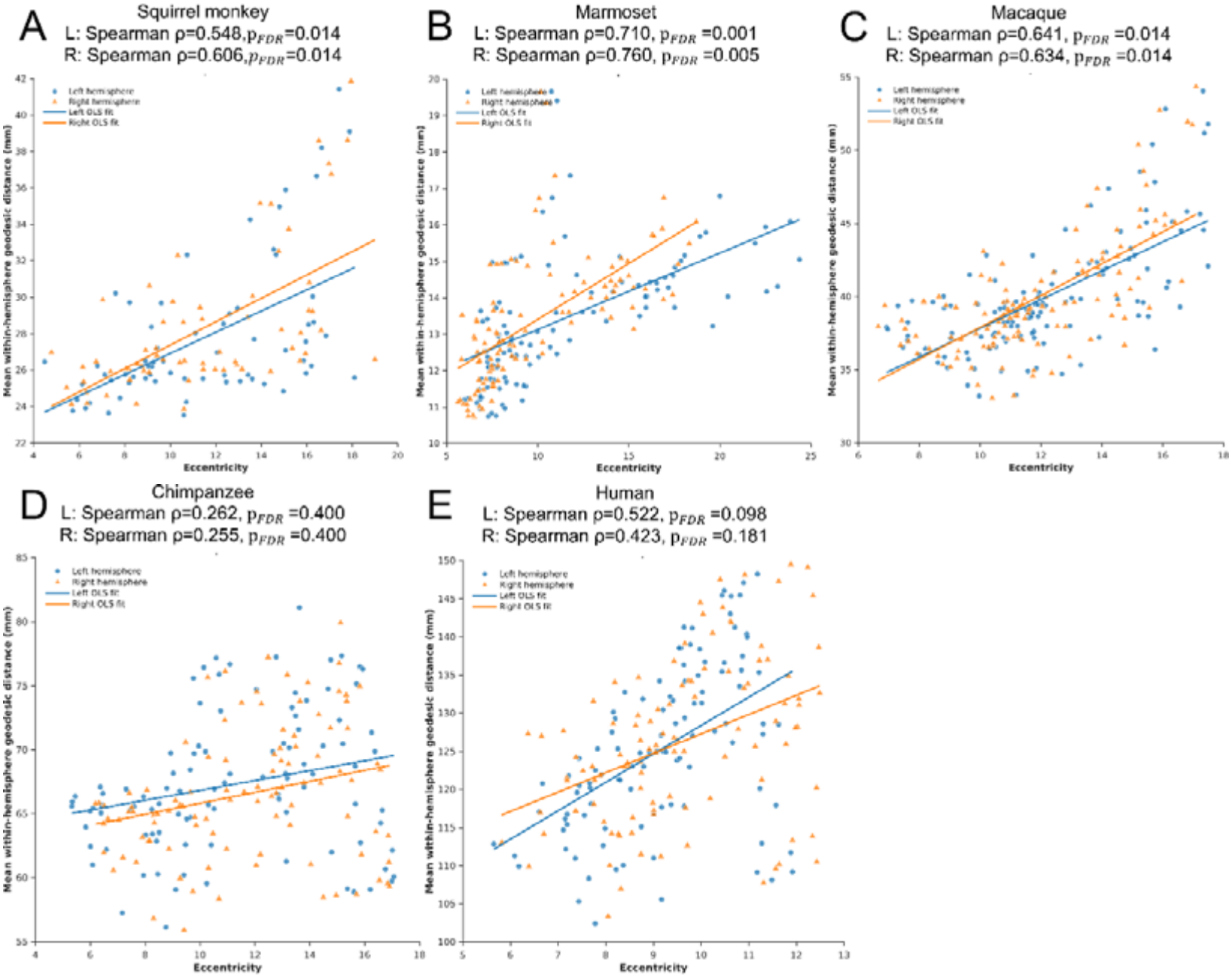
Correspondence between cortical geodesic distance and structural connectome manifold eccentricity across five primate species. (A–E) Correlations were calculated separately for squirrel monkeys, marmosets, macaques, chimpanzees, and humans. Each point represents one cortical region, with circles and triangles indicating the left and right hemispheres, respectively. Lines show hemisphere-specific ordinary least-squares fits for visualization only. Correlation coefficients (*ρ*) are shown separately for each hemisphere. FDR correction was applied across the five species separately within each hemisphere, yielding *p_FDR_* values. Statistical significance was defined as *p_FDR_* < 0.05.

In humans, positive correlations were observed in both hemispheres (left: *ρ*=0.522; right: *ρ*=0.423), but neither association remained significant after correction. Chimpanzees also showed positive associations (left: *ρ*=0.262; right: *ρ*=0.255), with neither hemisphere showing a significant association after correction.

### Structural connectivity gradients in relation to dual origin cortical geometry across primates

We next examined the spatial correspondence between structural connectivity gradients and geodesic distances from the two allocortical reference regions associated with the archicortical and paleocortical origins across the five species (Fig. 1C). Geodesic distances radiated outward from both allocortical origins in every species, with spatial separation varying across primates (Fig. 6). Specifically, in squirrel monkeys, marmosets, and macaques, distances increased mainly toward anterior and dorsal frontal cortex from the archicortex and toward occipital and posterior parietal territories from the paleocortex, with macaques showing partial dorsal overlap; in chimpanzees and humans, both maps largely overlapped toward dorsal frontal, sensorimotor, and parietal cortex. Accordingly, when projected onto the two-dimensional space defined by archicortex and paleocortex distances, cortical regions showed species-related distributional differences: regions were relatively dispersed in squirrel monkeys and marmosets, whereas those in macaques, chimpanzees, and humans formed more compact and elongated distributions. Within this space, G1 scores generally increased with archicortex distance, whereas G2 scores tended to increase with paleocortex distance. However, these two trends were less clearly separated in chimpanzees and humans, where regional gradient scores varied more obliquely across both distance dimensions.

**Fig. 6.**
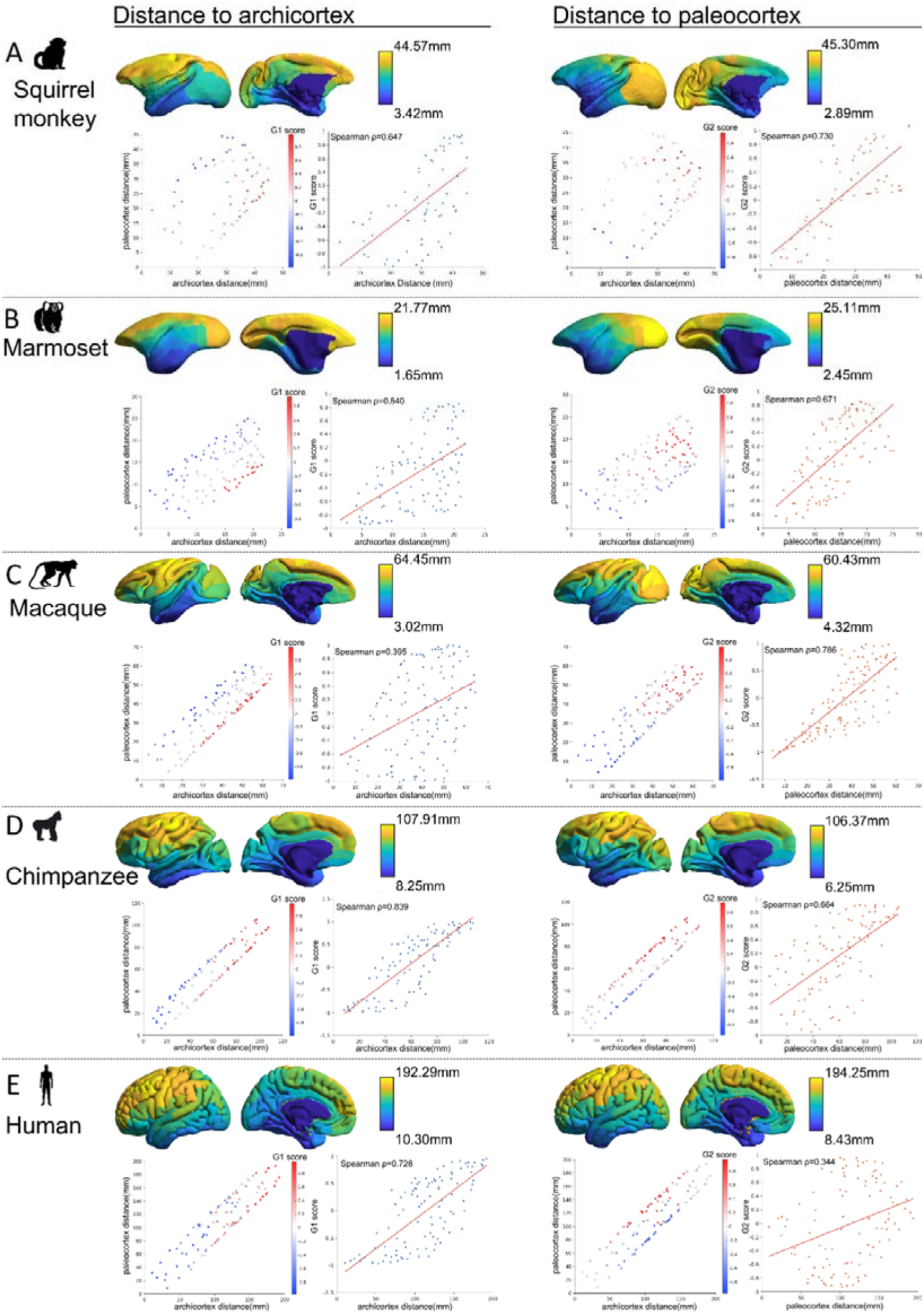
Structural connectivity gradients in relation to dual origin cortical geometry across five primate species. (A–E) Squirrel monkey, marmoset, macaque, chimpanzee, and human, respectively. Surface maps show archicortex distance from the parahippocampal area TF (left column) and paleocortex distance from the piriform cortex (right column). Two-dimensional plots display both distances colored by G1 or G2 scores, and adjacent scatterplots show G1–archicortex and G2–paleocortex correlations. Each point represents a bilateral-averaged cortical region, and red lines indicate ordinary least-squares fits. Spearman correlation coefficients (*ρ*) are shown. FDR correction was applied across G1–G3 separately for each species and origin.

Consistent with these spatial patterns, G1 was positively correlated with archicortex distance and G2 with paleocortex distance across all five species, although none of these associations reached statistical significance after spatial permutation testing and FDR correction (Fig. 6). For G1–archicortex distance, the strongest association was observed in chimpanzees (*ρ*=0.839, *p_FDR_*=0.148), followed by humans (*ρ*=0.728, *p_FDR_*=0.363), squirrel monkeys (*ρ*=0.647, *p_FDR_*=0.145), marmosets (*ρ*=0.540, *p_FDR_*=0.224), and macaques (*ρ*=0.395, *p_FDR_*=0.505).

Similarly, for G2–paleocortex distance, macaques exhibited the largest correlation coefficient (*ρ*=0.786, *p_FDR_*=0.201), followed by squirrel monkeys (*ρ*=0.730, *p_FDR_*=0.146), marmosets (*ρ*=0.671, *p_FDR_*=0.224), and chimpanzees (*ρ*=0.664, *p_FDR_*=0.216), whereas humans showed the smallest coefficient (*ρ*=0.344, *p_FDR_*=0.616).

### Hemispheric specialization of the principal structural connectivity gradient across primates

To characterize hemispheric differences within the shared macroscale gradient framework, we examined regional hemispheric asymmetry of the principal structural connectivity gradient (G1) in each species (Fig. 1C). The asymmetry index (AI) captured the left–right difference, with positive and negative values indicating leftward and rightward asymmetry, respectively. Significant regional asymmetry was observed in all five species, with both directions represented in each species (Fig. 7).

**Fig. 7.**
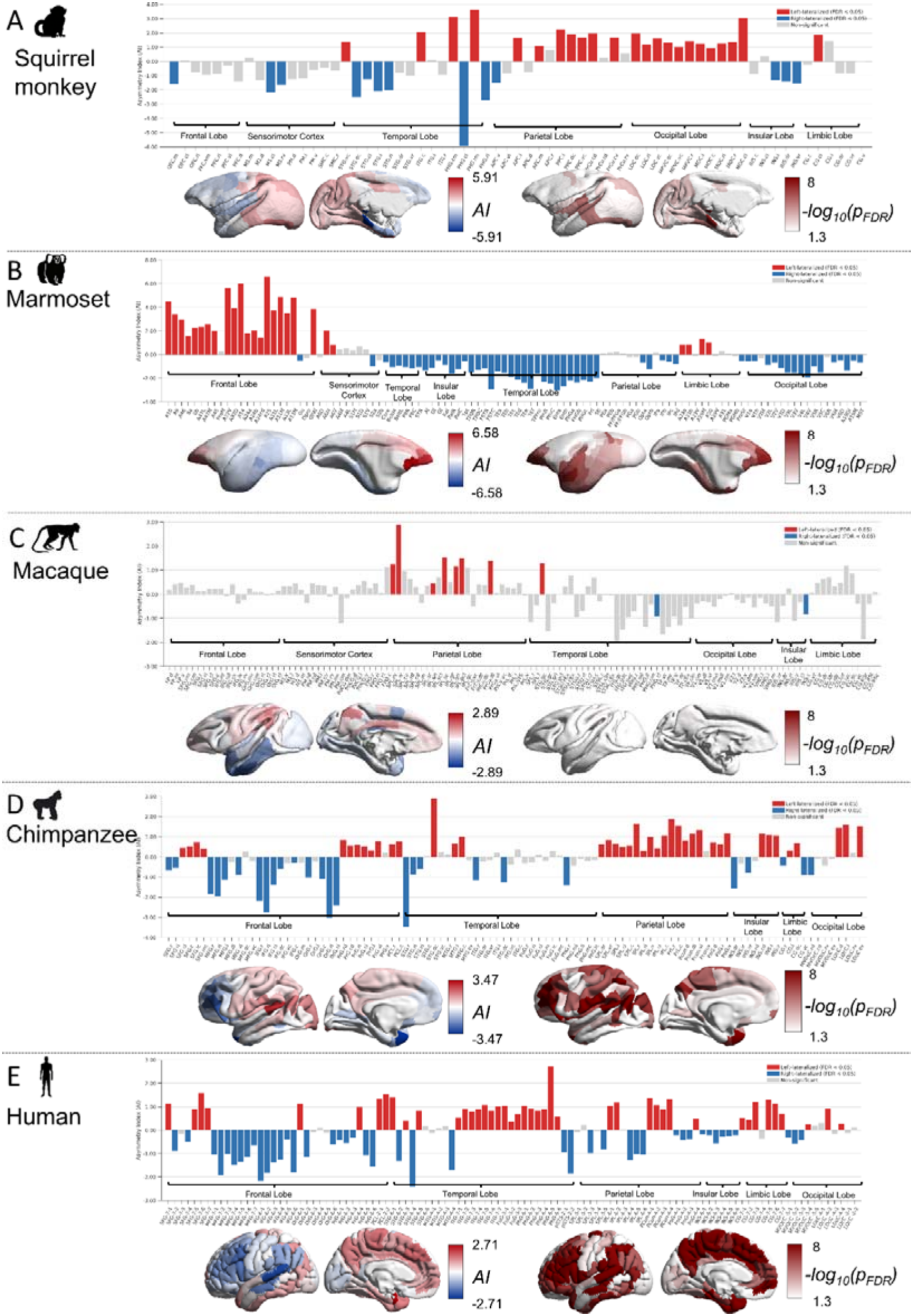
Regional hemispheric asymmetry of the principal structural connectivity gradient (G1) across five primate species. (A–E) Squirrel monkey, marmoset, macaque, chimpanzee, and human, respectively. Bar plots show the mean asymmetry index (AI) across individuals for each cortical region. Red and blue bars denote cortical regions showing significant leftward and rightward asymmetry, respectively, after Benjamini–Hochberg false discovery rate (FDR) correction; grey bars indicate nonsignificant regions. The left surface maps display regional AI values, and the right surface maps show *-log_10_(p_FDR_)*, where *p_FDR_* denotes the FDR-adjusted *p* value. Statistical significance was defined as *p_FDR_*<0.05.

The two New World monkey species showed different regional distributions and balances of asymmetry. In squirrel monkeys, 36 of 65 homologous cortical region pairs were significantly asymmetric, comprising 23 leftward and 13 rightward pairs. These regions were distributed mainly across temporal, parietal, and occipital cortices, with additional involvement of sensorimotor and insular areas. In marmosets, 83 of 106 pairs showed significant asymmetry, predominantly in the rightward direction: 57 pairs were rightward and 26 were leftward. Significant regions extended across frontal, temporal, insular, and occipital territories, with additional involvement of parietal and limbic areas.

Macaques showed significant asymmetry in 10 of 124 homologous cortical region pairs, comprising 8 leftward and 2 rightward pairs. These regions were concentrated mainly in the parietal cortex. Chimpanzees showed significant asymmetry in 67 of 100 cortical region pairs, with more leftward pairs (41) than rightward pairs (26). These regions were distributed across frontal, temporal, parietal, and occipital cortices, as well as insular and limbic areas. Humans showed significant asymmetry in 87 of 105 pairs, with an almost equal distribution of leftward (43) and rightward (44) pairs. Significant regions were widely distributed across frontal, temporal, parietal, insular, limbic, and occipital territories (Fig. 7, lower panels). A sensitivity analysis using a normalized asymmetry index yielded spatial patterns broadly consistent with those obtained using the primary asymmetry index (Supplementary Figs. S23–S24).

## Discussion

Across five primate species, independently estimated structural connectivity gradients revealed recurring spatial axes alongside distinct regional configurations in connectivity space. These findings address a central problem in comparative neuroscience: how a recognizable cortical architecture accommodates variation in distributed connectional organization. Specifically, the leading gradients aligned along anterior–posterior, dorsal–ventral, and medial–lateral orientations, with the principal gradient showing the highest spatial consistency across species, whereas the regional expression and relative contributions of G2 and G3 varied more noticeably. Within these shared axes, component-specific gradient ranges did not yield a single species ordering; instead, manifold measures further revealed species-specific variation in regional differentiation, with chimpanzees and humans exhibiting greater overall gradient spread and marmosets showing a more compact configuration. Moreover, cortical geodesic distance showed associations with manifold eccentricity, and structural connectivity gradients exhibited recurring spatial relationships with dual origin cortical geometry. Regional hemispheric asymmetry of G1 was also bidirectional across all five primates, varying in extent and spatial distribution across species. Supporting this broader taxonomic comparison, the connectivity-based Squirrel Monkey Brainnetome Atlas extends comparative connectomics to a second New World monkey and establishes an anatomical resource for investigating primate brain organization. Together, these findings reveal that primate structural connectomes share fundamental macroscale organizational principles while exhibiting species-specific differentiation in hierarchical organization and hemispheric specialization, providing new insights into the evolution of cortical network architecture.

### Shared and species-varying organization of structural connectivity gradients across primates

The recurrence of anterior–posterior, dorsal–ventral, and medial–lateral gradient orientations across all five primate species suggests that common spatial principles underlie the macroscale organization of primate cortical connectivity. This finding complements evidence for conserved properties of mammalian brain wiring and comparative connectivity blueprints that identify shared anatomical organization alongside regional connectional differences (Mars et al., 2018; Assaf et al., 2020). The anterior–posterior organization of G1 was particularly consistent, extending recent human structural connectivity findings across several major primate groups (Wang, Eichert, et al., 2025). Within this common topography, the regional expression of G2 and G3 varied more noticeably, and the relative eigenvalue contribution of G1 differed among species. These observations indicate that shared spatial orientations coexist with differences in the prominence and anatomical distribution of connectivity dimensions across species. The three-dimensional manifolds further showed continuous, partially overlapping distributions of sensorimotor, limbic, and association-related territories. Such graded relationships are consistent with structural gradient studies linking regional connectivity profiles to cortical microstructure and function (Vos de Wael et al., 2021). Accordingly, these shared spatial axes define a common macroscale architecture for continuous cortical organization, within which the extent of regional differentiation can still vary across species.

Within this shared gradient framework, gradient range and dispersion revealed distinct patterns of connectional differentiation. Chimpanzees exhibited the greatest G1 range and humans the greatest G2 range, whereas G3 followed a distinct interspecies profile. The changing species ordering across components indicates that interspecies variation is distributed unevenly across the principal dimensions of cortical connectivity. Eigenvalue-weighted range and three-dimensional dispersion captured complementary aspects of this organization, with greater weighted ranges in chimpanzees and humans, and the lowest manifold dispersion in marmosets. Together, these measures describe differences in the relative spread and configuration of cortical regions within the gradient representation. Previous human research has shown that changes in structural manifold organization accompany adolescent cortical differentiation, demonstrating the biological relevance of regional distributions in connectivity space (Park et al., 2021). Comparative anatomical work has likewise distinguished changes in cortical location from changes in white-matter projections (Eichert et al., 2020). Our findings extend this perspective by identifying how species differences are expressed across several dimensions of whole-cortex connectional organization.

The coexistence of recurring gradient orientations and different regional distributions connects the present findings to a broader account of cortical hierarchy. Tracing studies have identified parallel processing streams within the marmoset cortical hierarchy, while functional-gradient analyses reveal complementary dimensions separating sensory systems and differentiating unimodal from transmodal territories (Margulies et al., 2016; Theodoni et al., 2022; Tong et al., 2022). These studies emphasize the importance of considering multiple relationships among cortical territories when characterizing hierarchical organization. In our structural connectomes, a region ’ s position across G1 – G3 summarizes its connectional relationships within this multidimensional connectome architecture. The component-dependent species differences therefore support a multidimensional account of cortical hierarchy, suggesting that primate structural connectomes diversify through differential reorganization across conserved spatial axes rather than uniform expansion along a single hierarchical dimension.

### Cortical spatial embedding of structural connectome organization

Beyond species-varying distributions within the shared gradient framework, structural connectome organization is closely intertwined with the intrinsic spatial geometry of the cortical sheet. Cortical geometry provides a physical scaffold for long-range connections, and studies in humans and macaques have shown systematic relationships between cortical topography and connectivity distance (Oligschlager et al., 2017; 2019). Structural connectivity gradient studies have also related manifold eccentricity to connectivity distance and intracortical myelin-related measures (Vos de Wael et al., 2021). Recent studies have further linked cortical geometry to white-matter tract organization in humans and highlighted the contribution of geometric constraints to mammalian cortical connectome architecture (Li et al., 2025; Normand et al., 2026).

Consistent with this perspective, manifold eccentricity was positively associated with cortical geodesic distance across all five species, indicating that cortical regions with greater mean geodesic distance tended to occupy more peripheral positions within the structural connectome manifold. Notably, these bilateral associations remained significant after correction in all three monkey species, most strongly in marmosets, but not in chimpanzees or humans. These observations place the structural connectivity gradients within the physical architecture of the cortex rather than treating the connectome manifold as an entirely abstract embedding. However, the absence of statistically significant associations in chimpanzees and humans suggests that species-related differences in cortical expansion and connectional architecture may influence manifold organization, partially decoupling it from geodesic distance. Taken together, these findings indicate that cortical geometry provides a foundational spatial constraint on primate structural connectome organization, while additional anatomical and connectional factors contribute to species-specific organizational differentiation.

### Dual origin spatial scaffolding of primate structural connectome organization

Complementing global geodesic constraints, macroscale cortical organization can also be examined through the lens of two primordial allocortical origins. The dual origin theory proposes that cortical differentiation follows two major trends originating from the paleocortex and archicortex, corresponding to the paraolfactory and parahippocampal directions. Early comparative studies of cortical lamination across reptiles, monotremes, and marsupials provided the anatomical basis for this concept (Dart, 1934; Abbie, 1942), which was subsequently developed by Sanides (1969) and elaborated in comparative accounts of cortical architecture (Pandya et al., 2015; Garcia-Cabezas et al., 2023). Comparative connectomic studies further suggest that these origins are reflected not only in cytoarchitecture but also in the spatial organization of mammalian cortical connections (Goulas et al., 2019).

In the present study, structural connectivity gradients showed recurring spatial relationships with the two allocortical origins across the five primate species, alongside species-specific differences in their spatial configurations. The two allocortical distance maps showed species-related differences in their topographic overlap, with macaques showing partial dorsal overlap, in contrast to the more separated distributions in New World monkeys and the broader dorsal convergence observed in chimpanzees and humans. In the corresponding two-dimensional plots, cortical regions were relatively dispersed in squirrel monkeys and marmosets, whereas those in macaques, chimpanzees, and humans formed more compact and elongated distributions. Across species, G1 and G2 generally showed directional correspondence with archicortex and paleocortex distances, respectively. However, these patterns were less clearly separated in chimpanzees and humans, where gradient distributions showed more oblique and interwoven variations across the two distance dimensions, suggesting greater integration of the two origin-related trends within expanded association cortices.

Comparisons across neuroimaging modalities further clarify how dual origin geometry relates to macroscale gradients. Structural covariance analyses in humans and macaques identified posterior–anterior and inferior–superior organizational axes, with the inferior–superior axis aligning with dual origin predictions (Valk et al., 2020), while the principal gradient of the human functional similarity network was positively associated with distances from both the archicortex and paleocortex (Meng et al., 2022). In human cortical similarity networks, genetic gradients likewise showed convergence in highly differentiated cortical territories, but exhibited an opposite G1–G2 correspondence with the two allocortical origins compared with our structural connectomes (Sebenius et al., 2026). This contrast suggests that dual origin geometry does not map rigidly onto a fixed hierarchy of gradient axes; rather, its expression along each gradient dimension reflects both species-related cortical reorganization and the distinct network properties captured across modalities.

Taken together, these findings extend the dual origin framework to comparative analyses of primate structural connectivity gradients. Although the positive correlations did not reach statistical significance after spatial permutation testing and FDR correction, the recurring directional relationships between gradient dimensions and the two cortical origins point to a shared spatial scaffolding, whereas differences in their joint spatial distributions and gradient configurations reflect species-related variation. Thus, dual origin spatial organization provides an additional perspective for understanding how common macroscale organizational tendencies coexist with species-specific differentiation in primate structural connectomes.

### Hemispheric specialization of structural connectivity organization

Beyond these spatial dimensions, hemispheric organization provides another dimension through which shared macroscale connectivity principles can be differentially expressed. In the present study, asymmetry of the principal structural connectivity gradient (G1) was regionally heterogeneous rather than uniformly lateralized. Significant leftward and rightward asymmetries co-occurred across cortical regions in all five species, whereas their extent, directional balance, and spatial distribution differed: squirrel monkeys and chimpanzees showed a leftward predominance, marmosets showed a rightward predominance, macaques displayed a limited, predominantly leftward pattern concentrated mainly in the parietal cortex, and humans exhibited nearly balanced leftward and rightward patterns. These findings align with comparative accounts of brain lateralization and highlight the region-specific nature of hemispheric asymmetry, reflecting interhemispheric differences in connectivity profiles along the principal axis rather than a uniform hemispheric shift (Toga & Thompson, 2003; Gunturkun et al., 2020; Wan et al., 2022).

Comparisons with previous studies of regional connectional and anatomical asymmetry clarify how these species-specific G1 patterns relate to other dimensions of hemispheric specialization. Comparative analyses of the inferior parietal lobule have identified partly similar patterns of subregional asymmetry in chimpanzees and humans, whereas no significant asymmetries in this region were detected in macaques (Cheng et al., 2021). Similarly, sulcal morphometry has revealed population-level asymmetries in several cortical sulci in chimpanzees, whereas macaques showed a more limited pattern, with a significant effect detected for the surface area of the superior temporal sulcus (Bogart et al., 2012). However, longitudinal MRI studies have reported leftward volume asymmetry in the frontal and parietal lobes of rhesus macaques from early postnatal development onward (Scott et al., 2016). Taken together, these findings indicate that macaque hemispheric asymmetry varies according to the anatomical features, spatial scales, and developmental periods examined, providing a broader context for the localized, predominantly leftward G1 asymmetries observed in our study. Moreover, anatomical studies have identified leftward volume asymmetry involving temporal and ventral premotor regions in marmosets (Mundinano et al., 2026), in contrast to the predominantly rightward distribution of significant G1 asymmetries in the present study. The differing patterns reported across these studies highlight the distinction between anatomical asymmetry and gradient-score asymmetry. G1 asymmetry therefore provides a complementary macroscale description of hemispheric organization across primate species.

### The squirrel monkey atlas as a comparative connectomics resource

A key methodological contribution of this study was the construction of the Squirrel Monkey Brainnetome Atlas, which comprises 176 regions, including 130 cortical and 46 subcortical parcels. By subdividing anatomically defined territories according to whole-brain structural connectivity profiles, the atlas provides a regional framework for reconstructing squirrel monkey structural connectomes and investigating whole-brain organization. Its inclusion in the present study extends cross-species gradient analyses to a second New World monkey, facilitating comparisons within New World monkeys and across major primate groups to characterize shared and species-specific features of structural connectivity.

The reliability of the parcellation was assessed using complementary measures of stability, inter-individual consistency, interhemispheric correspondence, and spatial continuity (Supplementary Figs. S1–S22). In addition, several broad cortical territories in our atlas correspond anatomically to regions characterized in previous squirrel monkey studies. For example, histological and tracer-based investigations have delineated the cytoarchitecture and connectivity of motor and somatosensory regions, including primary motor and anterior parietal areas (Cerkevich & Kaas, 2019; Schilling et al., 2019). Visual cortical areas have also been distinguished using tracer injections combined with cytochrome oxidase and myelin staining, providing comparative references for our occipital visual regions (Cusick & Kaas, 1988). Furthermore, tracer studies of vestibular-related cortical areas have mapped connections involving the parieto-insular region, area 3aV, and adjacent parietal and temporal territories, offering converging anatomical and connectional support for our insular and neighboring cortical parcels (Guldin et al., 1992). These anatomical correspondences, together with the complementary quantitative assessments of parcellation reliability, support the anatomical plausibility and internal consistency of the resulting atlas.

Beyond its role in the present five-species comparison, the atlas provides a reusable framework for future investigations of squirrel monkey brain organization. By defining both cortical and subcortical regions according to their structural connectivity profiles, it complements existing anatomical resources and supports further integration of connectivity, histological, and functional evidence in comparative primate neuroscience.

### Methodological considerations, limitations, and future directions

The five datasets differed in acquisition protocols, spatial resolution, sample size and parcellation scale, as is common in comparative neuroimaging studies using independently acquired primate data (Mars et al., 2014). A common downstream analytical framework improved consistency across datasets while preserving species-appropriate anatomical representations. Estimating gradients independently using species-specific parcellations preserved each species’ anatomical representation and enabled comparison of macroscale connectional organization. More detailed comparisons between homologous cortical territories would benefit from explicit cross-species alignment. Future studies combining more closely matched acquisition protocols with comparable parcellation scales would help assess the robustness of the observed patterns and refine their regional anatomical interpretation.

Diffusion MRI tractography provides indirect estimates of anatomical connectivity and is sensitive to complex fiber configurations, particularly branching and turning pathways (Grisot et al., 2021). Multiple internal assessments supported the consistency of the squirrel monkey parcellation. Integrating histological and tracer data in future studies would provide complementary anatomical validation by relating connectivity-defined regions to tissue architecture and experimentally established projections. Such comparisons would strengthen the biological interpretation of the atlas and extend its value for comparative connectomics.

The five sampled species span several major primate groups, providing a basis for examining shared and species-varying features of cortical organization. Broader taxonomic sampling would extend these comparisons across a greater proportion of primate diversity. Combined with explicit cortical homology models and phylogenetically informed analyses, denser sampling would help determine how the shared macroscale organization identified here relates to regional variation and lineage history (Felsenstein, 1985). These extensions would test the generality of the present findings and support a more comprehensive account of how cortical connectional architecture varies across primates.

## Conclusion

Primate structural connectomes exhibit recurring cortical axes alongside species-specific configurations of regional connectional differentiation. The changing species patterns across gradient components, their geometric associations and their bidirectional hemispheric asymmetries show why cortical organization requires a multidimensional comparative description. Shared gradient topography does not imply equivalent distributions of cortical regions within the connectome manifold, nor does variation along a single component yield a uniform species ordering across the cortex. By integrating gradient mapping, manifold measures, cortical geometry and regional asymmetry, this study disentangles complementary dimensions of structural connectivity that cannot be captured by a single hierarchical axis. The Squirrel Monkey Brainnetome Atlas broadens the anatomical foundation for these comparisons and supports future integration with histological and functional evidence. Together, the resource and findings advance cross-species connectomics by providing a framework for relating common cortical organization to the diversity of primate connectional architecture.

## Materials and methods

### Primate datasets

Diffusion MRI datasets from five primate species were included in this study: squirrel monkeys (*Saimiri sciureus*; n = 15) (Orset et al., 2023), marmosets (*Callithrix jacchus*; n = 24) (Tian et al., 2022), macaques (*Macaca mulatta*; n = 8) (Shen et al., 2019), chimpanzees (*Pan troglodytes*; n = 46) (Chen et al., 2013), and humans (*Homo sapiens*; n = 40) (Van Essen et al., 2013). All animal datasets were obtained from previously approved studies, with the original experimental procedures reviewed and approved by the relevant institutional animal care and use committees. The human dataset was obtained from the Human Connectome Project (HCP), under its original ethical approval and informed-consent procedures. The present study involved secondary analyses of previously acquired data only, and no new animal experiments or participant recruitment were conducted. Details of the original ethical approvals are provided in the Supplementary Methods. For each species, diffusion MRI data, corresponding structural images, and species-specific anatomical templates were used for atlas registration and spatial normalization during structural connectome reconstruction. Further details of the demographic characteristics, MRI acquisition parameters, data sources, species-specific reference templates, cortical parcellations, and original animal ethical approvals are provided in the Supplementary Methods.

### Data preprocessing

Diffusion MRI preprocessing followed dataset-specific procedures. For the squirrel monkey dataset, diffusion-weighted images were corrected for eddy-current distortions and head motion using FSL (Jenkinson et al., 2012). Brain masks were generated from non-diffusion-weighted images using the Brain Extraction Tool (BET), visually inspected, and manually refined in ITK-SNAP when necessary (Yushkevich et al., 2006). Fiber-orientation distributions were subsequently estimated using bedpostx to support probabilistic tractography (Behrens et al., 2007).

For the marmoset, macaque, chimpanzee, and human datasets, we used diffusion MRI datasets preprocessed and quality-controlled according to their original acquisition pipelines. For all species, spatial normalization was performed relative to the corresponding species-specific anatomical template. Further details of the species-specific reference templates and registration procedures are provided in the Supplementary Methods.

### Constructing the Connectivity-based Squirrel Monkey Brainnetome Atlas

We constructed the Squirrel Monkey Brainnetome Atlas using a pipeline adapted and refined from our previous connectivity-based atlas construction frameworks (Fan et al., 2016; Wang et al., 2018; Cheng et al., 2021). Using macroscopic anatomical landmarks, we delineated 22 initial regions of interest (ROIs) in each hemisphere on the VALiDATe29 template (Schilling et al., 2017). These encompassed 15 cortical and 7 subcortical regions per hemisphere and served as the anatomical starting regions for connectivity-based subdivision.

For each individual, the initial ROIs were transformed from template space into diffusion space. Probabilistic tractography was performed from each voxel within an ROI to characterize its whole-brain structural connectivity profile. Pairwise similarity between these connectivity profiles was used to generate a connectivity similarity matrix for each initial ROI. Spectral clustering was then applied to identify groups of voxels with similar connectivity patterns, yielding candidate parcellation solutions with different numbers of subdivisions.

Candidate solutions were assessed for parcellation stability, inter-individual consistency, interhemispheric correspondence, and spatial continuity. The final parcellation for each ROI was determined by integrating these quantitative assessments with anatomical inspection. Individual parcellation results were transformed back into VALiDATe29 template space and integrated at the group level. The selected subdivisions were combined to form the whole-brain Squirrel Monkey Brainnetome Atlas. Cortical parcels were subsequently projected onto reconstructed cortical surfaces (Marcus et al., 2011; Roumazeilles et al., 2022) for visualization and surface-based analyses. Detailed tractography parameters, candidate solutions, and atlas-quality assessments are provided in the Supplementary Methods and Supplementary Figs. S1–S22.

### Structural connectome reconstruction and structural connectivity gradient mapping across primates

To incorporate the squirrel monkey atlas into the five-species comparison, we reconstructed cortical structural connectomes using species-specific parcellations and analyzed them within a common gradient-mapping framework. Network nodes were defined by the Squirrel Monkey Brainnetome Atlas developed here, our previously established Brainnetome Atlases for macaques, chimpanzees, and humans, and a connectivity-based atlas for marmosets (Fan et al., 2016; Liu et al., 2018; Lu et al., 2024; Wang, Cheng, et al., 2025). These parcellations comprised 130 cortical regions in squirrel monkeys, 212 in marmosets, 248 in macaques, 200 in chimpanzees, and 210 in humans. Individual weighted structural connectomes were reconstructed using probabilistic tractography. The same tracking parameter settings were applied across all five species, as detailed in the Supplementary Methods.

Within each species, individual structural connectomes were averaged to obtain a group-average connectivity matrix. A distance-dependent consensus mask was generated (Betzel et al., 2019) and applied to the log-transformed group-average connection weights, log(1+*w*), to construct the weighted group-representative structural connectome.

Structural connectivity gradients were estimated independently for each species using BrainSpace (Vos de Wael et al., 2020). Left- and right-hemisphere intrahemispheric connectivity matrices were analyzed separately. Regional connectivity profiles were sparsified by retaining the strongest 10% of connections, followed by cosine similarity and diffusion map embedding (Coifman & Lafon, 2006) with α = 0.5 and automatic diffusion-time estimation. The first three structural connectivity gradients (G1–G3) were retained to define the three-dimensional structural connectome manifold. To establish group references, each component was standardized, oriented according to a consistent anatomical convention, and rescaled to [−1, 1] to facilitate comparison of relative spatial distributions across species.

Individual structural connectivity gradients were estimated separately for each hemisphere. Individual gradients were aligned to the corresponding species- and hemisphere-specific group references using Procrustes alignment (Vos de Wael et al., 2020).

### Cross-species analyses of structural connectivity gradient organization

#### Cross-species gradient range and dispersion

To control for species-level differences in raw embedding magnitude when comparing gradient extent and manifold dispersion across species, aligned individual gradients were standardized separately for each component and rescaled to [−1, 1] for these cross-species comparisons. Gradient range was calculated separately for G1, G2, and G3 as the difference between the 95th and 5th percentiles of regional gradient scores (Taylor et al., 2026). We also calculated an eigenvalue-weighted gradient range to summarize differentiation across G1–G3 while accounting for their relative contributions. For each individual, eigenvalues derived from the diffusion map embedding were averaged across the left and right hemispheres for each component. Each averaged eigenvalue was divided by the sum of the averaged eigenvalues for G1–G3, yielding three weights that summed to one. The weighted range was then calculated as the sum of the component-specific ranges multiplied by their corresponding weights.

Gradient dispersion characterized the spread of cortical regions within the three-dimensional structural connectome manifold defined by G1–G3. For each individual, manifold eccentricity was calculated as the Euclidean distance of each cortical region from the centroid of the corresponding species-specific group-level structural connectome manifold (Bethlehem et al., 2020; Park et al., 2021). Individual gradient dispersion was defined as the mean squared eccentricity across all cortical ROIs (Bethlehem et al., 2020). Species differences in G1–G3 gradient range, eigenvalue-weighted gradient range, and dispersion were evaluated using pairwise two-sided Welch’s t-tests. For each metric, the *p* values across the ten pairwise species comparisons were corrected using the Benjamini–Hochberg FDR procedure. FDR-adjusted *p* < 0.05 was considered statistically significant.

### Cortical geometry and structural connectome organization

To test whether the spatial organization of the structural connectome manifold is related to the cortical spatial layout, we examined the association between cortical geodesic distance and manifold eccentricity within each species. Geodesic distance was defined as the length of the shortest path along the species-specific cortical surface. Vertex-wise distances were parcellated to generate a region-to-region distance matrix for each hemisphere (Oligschlager et al., 2017; 2019). After excluding diagonal self-distances, we calculated each region’s mean geodesic distance to all remaining cortical regions within the same hemisphere. Manifold eccentricity maps for within-species geometric analyses were calculated from the unnormalized, Procrustes-aligned individual G1–G3 gradients. For each individual and hemisphere, eccentricity was defined as the Euclidean distance between each cortical region and the centroid of the corresponding species-specific group gradient manifold in the three-dimensional G1–G3 space (Park et al., 2021; Vos de Wael et al., 2021). Individual regional eccentricity values were averaged across subjects to generate group-level eccentricity maps for each hemisphere. Spearman rank correlations between mean geodesic distance and manifold eccentricity were calculated separately for each species and hemisphere.

To further examine the spatial correspondence between structural connectivity gradients and dual origin cortical organization, we obtained geodesic distances from the parahippocampal area TF, used to index the archicortical trend, and from the piriform cortex, representing the paleocortical origin (Goulas et al., 2019; Meng et al., 2022; Sebenius et al., 2026). These distances were extracted from the same species-specific surface-based distance matrices described above. For each species, archicortex and paleocortex distances and group-reference gradient scores were averaged across hemispheres. Spearman rank correlations were calculated between each of G1–G3 and geodesic distances from each reference region.

For both analyses, statistical significance was assessed using 10,000 spherical spin permutations to account for cortical spatial autocorrelation, and spin-based p values were corrected for multiple comparisons using the Benjamini–Hochberg FDR procedure (Alexander-Bloch et al., 2018; Vos de Wael et al., 2020). Specifically, FDR correction was applied across the five species separately within each hemisphere for the geodesic distance–manifold eccentricity correlations, and across G1–G3 separately for each species and origin for the dual origin correlations. FDR-adjusted p < 0.05 was considered statistically significant.

### Hemispheric asymmetry of the principal structural connectivity gradient across primates

To characterize hemispheric differences in the principal structural connectivity gradient, we calculated hemispheric asymmetry from the unnormalized, Procrustes-aligned individual G1 values between homologous cortical regions within each species. For each individual and cortical region pair, the asymmetry index (AI) was calculated as:

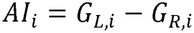

where *G_L,i_* and *G_R,i_* denote the G1 scores of the *i*th gradient scores of the homologous cortical region pair in the left and right hemispheres, respectively. Positive AI values indicate higher G1 scores on the left and were designated leftward asymmetry; negative values indicate higher scores on the right and were designated rightward asymmetry. This score-difference measure follows previous gradient-based analysis of hemispheric organization (Wan et al., 2022).

For each cortical ROI pair, a two-sided one-sample *t*-test was used to assess whether the individual AI values differed from zero. The resulting *p* values were corrected using the Benjamini–Hochberg FDR procedure, with FDR-adjusted *p* < 0.05 considered statistically significant.

To assess sensitivity to AI formulation, we repeated the analysis using a normalized asymmetry index, calculated as the left–right difference divided by the sum of the positively shifted left- and right-hemisphere gradient scores. Detailed definitions are provided in the Supplementary Methods.

## Acknowledgments

This work was supported by Brain Science and Brain-like Intelligence Technology - National Science and Technology Major Project (Grant No. 2021ZD0200203), Guangxi Natural Science Foundation (Grant No. 2024GXNSFBA010212), Innovation Project of Guangxi Graduate Education (Grant No. YCSW2026746), Guangxi Science and Technology Base and Talent Special Project (Grant No. AD22035125), the Natural Science Foundation of China (Grant Nos. 82202253, 62336007, 82072099, 62201519), and the Guangxi Bagui Young Scholar Program. L. Cheng acknowledges Guangxi Academy of Artificial Intelligence and Nanning Research Institute, Guilin University of Electronic Technology.

## Author Contributions Statement

D.H., L.C., L.F., and T.J. conceived and designed this project. D.H., Y.W. and X.L. performed the data processing and analyses. D.H. wrote the original manuscript. T.W., H.Z., M.Z., D.Z., Y.Z., T.J., L.F., and L.C. reviewed and revised the manuscript.

## Declaration of generative AI and AI-assisted technologies in the writing process

During the preparation of this work, the authors used ChatGPT in order to assist with the readability and language of the manuscript. After using this tool, the authors reviewed and edited the content as needed and take full responsibility for the content of the published article.

## Data and code availability

The squirrel monkey data are available from the Disconnectome Project under a CC0 1.0 public domain license and are accessible at http://saimiri.bcblab.com. The marmoset data are available from Marmoset Brain Mapping Project (www.marmosetbrainmapping.org/data.html). The human data are available from the Human Connectome Project (https://www.humanconnectome.org). The chimpanzee data are available at the National Chimpanzee Brain Resource (http://www.chimpanzeebrain.org/). The TVB macaque data are available at https://doi.org/10.18112/openneuro.ds001875.v1.0.3. The VALiDATe29 atlas is made freely available to the scientific community (http://www.nitrc.org/projects/validate29). Codes for connectome manifold generation are available at https://doi.org/10.1038/s42003-020-0794-7. The connectivity-based squirrel monkey brain atlas and associated files generated in this study will be publicly available upon publication at https://brainnetomeatlas.cn.

Preprocessing was performed using FreeSurfer v.7.4.1 (http://surfer.nmr.mgh.harvard.edu/) and FSL v.6.0.7 (https://fsl.fmrib.ox.ac.uk/fsl/fslwiki). Brain maps were presented using Workbench v.2.0.0 (https://www.humanconnectome.org/software/connectome-workbench). The tracts were visualized using ITK-SNAP 3.8.0 (http://www.itksnap.org/) and ParaView 5.13.0 (https://www.paraview.org/). The BrainSpace toolbox used for connectome manifold generation and gradient analysis is publicly available at https://github.com/MICA-MNI/BrainSpace.

## References

Abbie, A. A. (1942). Cortical lamination in a polyprotodont marsupial, Perameles nasuta. Journal of Comparative Neurology, 76.

Alexander-Bloch, A. F., Shou, H., Liu, S., Satterthwaite, T. D., Glahn, D. C., Shinohara, R. T., Vandekar, S. N., & Raznahan, A. (2018). On testing for spatial correspondence between maps of human brain structure and function. Neuroimage, 178, 540–551. 10.1016/j.neuroimage.2018.05.070

Assaf, Y., Bouznach, A., Zomet, O., Marom, A., & Yovel, Y. (2020). Conservation of brain connectivity and wiring across the mammalian class. Nature Neuroscience, 23(7), 805–808. 10.1038/s41593-020-0641-7

Behrens, T. E. J., Berg, H. J., Jbabdi, S., Rushworth, M. F. S., & Woolrich, M. W. (2007). Probabilistic diffusion tractography with multiple fibre orientations: What can we gain? Neuroimage, 34(1), 144–155. 10.1016/j.neuroimage.2006.09.018

Bethlehem, R. A. I., Paquola, C., Seidlitz, J., Ronan, L., Bernhardt, B., Consortium, C. C., & Tsvetanov, K. A. (2020). Dispersion of functional gradients across the adult lifespan. Neuroimage, 222, 117299. 10.1016/j.neuroimage.2020.117299

Betzel, R. F., Griffa, A., Hagmann, P., & Misic, B. (2019). Distance-dependent consensus thresholds for generating group-representative structural brain networks. Netw Neurosci, 3(2), 475–496. 10.1162/netn_a_00075

Bogart, S. L., Mangin, J. F., Schapiro, S. J., Reamer, L., Bennett, A. J., Pierre, P. J., & Hopkins, W. D. (2012). Cortical sulci asymmetries in chimpanzees and macaques: a new look at an old idea. Neuroimage, 61(3), 533–541. 10.1016/j.neuroimage.2012.03.082

Cerkevich, C. M., & Kaas, J. H. (2019). Corticocortical projections to area 1 in squirrel monkeys (Saimiri sciureus). Eur J Neurosci, 49(8), 1024–1040. 10.1111/ejn.13884

Chen, X., Errangi, B., Li, L., Glasser, M. F., Westlye, L. T., Fjell, A. M., Walhovd, K. B., Hu, X., Herndon, J. G., Preuss, T. M., & Rilling, J. K. (2013). Brain aging in humans, chimpanzees (Pan troglodytes), and rhesus macaques (Macaca mulatta): magnetic resonance imaging studies of macro-and microstructural changes. Neurobiology of Aging, 34(10), 2248–2260. 10.1016/j.neurobiolaging.2013.03.028

Cheng, L., Zhang, Y., Li, G., Wang, J., Sherwood, C., Gong, G., Fan, L., & Jiang, T. (2021). Connectional asymmetry of the inferior parietal lobule shapes hemispheric specialization in humans, chimpanzees, and rhesus macaques. Elife, 10. 10.7554/eLife.67600

Coifman, R. R., & Lafon, S. (2006). Diffusion maps. Applied and Computational Harmonic Analysis, 21(1), 5–30. 10.1016/j.acha.2006.04.006

Cusick, C. G., & Kaas, J. H. (1988). Cortical connections of area 18 and dorsolateral visual cortex in squirrel monkeys. Visual Neuroscience, 1(2), 211–237. 10.1017/S0952523800001486

Dart, R. A. (1934). The Dual Structure of the Neopallium: its History and Significance. J Anat, 69(Pt 1), 3–19.

Eichert, N., Robinson, E. C., Bryant, K. L., Jbabdi, S., Jenkinson, M., Li, L., Krug, K., Watkins, K. E., & Mars, R. B. (2020). Cross-species cortical alignment identifies different types of anatomical reorganization in the primate temporal lobe. Elife, 9. 10.7554/eLife.53232

Fan, L., Li, H., Zhuo, J., Zhang, Y., Wang, J., Chen, L., Yang, Z., Chu, C., Xie, S., Laird, A. R., Fox, P. T., Eickhoff, S. B., Yu, C., & Jiang, T. (2016). The Human Brainnetome Atlas: A New Brain Atlas Based on Connectional Architecture. Cereb Cortex, 26(8), 3508–3526. 10.1093/cercor/bhw157

Felleman, D. J., & Van Essen, D. C. (1991). Distributed Hierarchical Processing in the Primate Cerebral Cortex. Cerebral Cortex, 1(1), 1–47. 10.1093/cercor/1.1.1-a

Felsenstein, J. (1985). Phylogenies and the Comparative Method. The American Naturalist, 125, 1 – 15.

Garcia-Cabezas, M. A., Hacker, J. L., & Zikopoulos, B. (2023). Homology of neocortical areas in rats and primates based on cortical type analysis: an update of the Hypothesis on the Dual Origin of the Neocortex. Brain Struct Funct, 228(5), 1069–1093. 10.1007/s00429-022-02548-0

Goulas, A., Margulies, D. S., Bezgin, G., & Hilgetag, C. C. (2019). The architecture of mammalian cortical connectomes in light of the theory of the dual origin of the cerebral cortex. Cortex, 118, 244–261. 10.1016/j.cortex.2019.03.002

Grisot, G., Haber, S. N., & Yendiki, A. (2021). Diffusion MRI and anatomic tracing in the same brain reveal common failure modes of tractography. Neuroimage, 239, 118300. 10.1016/j.neuroimage.2021.118300

Guldin, W. O., Akbarian, S., & Grüsser, O.-J. (1992). Cortico-cortical connections and cytoarchitectonics of the primate vestibular cortex: A study in squirrel monkeys (Saimiri sciureus). Journal of Comparative Neurology, 326(3), 375–401. 10.1002/cne.903260306

Gunturkun, O., Strockens, F., & Ocklenburg, S. (2020). Brain Lateralization: A Comparative Perspective. Physiol Rev, 100(3), 1019–1063. 10.1152/physrev.00006.2019

Huntenburg, J. M., Bazin, P.-L., & Margulies, D. S. (2018). Large-Scale Gradients in Human Cortical Organization. Trends in Cognitive Sciences, 22(1), 21–31. 10.1016/j.tics.2017.11.002

Jenkinson, M., Beckmann, C. F., Behrens, T. E. J., Woolrich, M. W., & Smith, S. M. (2012). FSL. Neuroimage, 62(2), 782–790. 10.1016/j.neuroimage.2011.09.015

Li, D., Zalesky, A., Wang, Y., Wang, H., Ma, L., Cheng, L., Banaschewski, T., Barker, G. J., Bokde, A. L. W., Bruhl, R., Desrivieres, S., Flor, H., Garavan, H., Gowland, P., Grigis, A., Heinz, A., Lemaitre, H., Martinot, J. L., Martinot, M. P.,…Consortium, I. (2025). Mapping the coupling between tract reachability and cortical geometry of the human brain. Nat Commun, 16(1), 7489. 10.1038/s41467-025-62812-9

Liu, C., Ye, F. Q., Yen, C. C., Newman, J. D., Glen, D., Leopold, D. A., & Silva, A. C. (2018). A digital 3D atlas of the marmoset brain based on multi-modal MRI. Neuroimage, 169, 106–116. 10.1016/j.neuroimage.2017.12.004

Lu, Y., Cui, Y., Cao, L., Dong, Z., Cheng, L., Wu, W., Wang, C., Liu, X., Liu, Y., Zhang, B., Li, D., Zhao, B., Wang, H., Li, K., Ma, L., Shi, W., Li, W., Ma, Y., Du, Z.,…Jiang, T. (2024). Macaque Brainnetome Atlas: A multifaceted brain map with parcellation, connection, and histology. Sci Bull (Beijing), 69(14), 2241–2259. 10.1016/j.scib.2024.03.031

Marcus, D. S., Harwell, J., Olsen, T., Hodge, M., Glasser, M. F., Prior, F., Jenkinson, M., Laumann, T., Curtiss, S. W., & Van Essen, D. C. (2011). Informatics and data mining tools and strategies for the human connectome project. Front Neuroinform, 5, 4. 10.3389/fninf.2011.00004

Margulies, D. S., Ghosh, S. S., Goulas, A., Falkiewicz, M., Huntenburg, J. M., Langs, G., Bezgin, G., Eickhoff, S. B., Castellanos, F. X., Petrides, M., Jefferies, E., & Smallwood, J. (2016). Situating the default-mode network along a principal gradient of macroscale cortical organization. Proc Natl Acad Sci U S A, 113(44), 12574–12579. 10.1073/pnas.1608282113

Mars, R. B., Neubert, F. X., Verhagen, L., Sallet, J., Miller, K. L., Dunbar, R. I., & Barton, R. A. (2014). Primate comparative neuroscience using magnetic resonance imaging: promises and challenges. Front Neurosci, 8, 298. 10.3389/fnins.2014.00298

Mars, R. B., Sotiropoulos, S. N., Passingham, R. E., Sallet, J., Verhagen, L., Khrapitchev, A. A., Sibson, N., & Jbabdi, S. (2018). Whole brain comparative anatomy using connectivity blueprints. Elife, 7. 10.7554/eLife.35237

Meng, Y., Yang, S., Xiao, J., Lu, Y., Li, J., Chen, H., & Liao, W. (2022). Cortical gradient of a human functional similarity network captured by the geometry of cytoarchitectonic organization. Commun Biol, 5(1), 1152. 10.1038/s42003-022-04148-4

Mesulam, M. M. (1998). From sensation to cognition. Brain, 121(6), 1013–1052. 10.1093/brain/121.6.1013

Mundinano, I. C., Atapour, N., Jiang, K., Samandra, R., Liu, C., Mansouri, F. A., & Rosa, M. G. P. (2026). Highly consistent anatomical asymmetry in a small primate brain: left is always larger in the marmoset monkey. Commun Biol. 10.1038/s42003-026-10576-3

Normand, F., Gajwani, M., Cao, T., Cruddas, J., Sangchooli, A., Oldham, S., Holmes, A., Robinson, P. A., Pang, J. C., & Fornito, A. (2026). Geometric constraints on the architecture of mammalian cortical connectomes. Cell. 10.1016/j.cell.2026.05.048

Oligschlager, S., Huntenburg, J. M., Golchert, J., Lauckner, M. E., Bonnen, T., & Margulies, D. S. (2017). Gradients of connectivity distance are anchored in primary cortex. Brain Struct Funct, 222(5), 2173–2182. 10.1007/s00429-016-1333-7

Oligschlager, S., Xu, T., Baczkowski, B. M., Falkiewicz, M., Falchier, A., Linn, G., & Margulies, D. S. (2019). Gradients of connectivity distance in the cerebral cortex of the macaque monkey. Brain Struct Funct, 224(2), 925–935. 10.1007/s00429-018-1811-1

Orset, T., Royo, J., Santin, M. D., Pouget, P., & Thiebaut de Schotten, M. (2023). A new open, high-resolution, multishell, diffusion-weighted imaging dataset of the living squirrel monkey. Sci Data, 10(1), 224. 10.1038/s41597-023-02126-x

Pandya, D., Seltzer, B., Petrides, M., & Cipolloni, P. B. (2015). Cerebral Cortex: Architecture, Connections, and the Dual Origin Concept. Oxford University Press. 10.1093/med/9780195385151.001.0001

Park, B. Y., Bethlehem, R. A., Paquola, C., Lariviere, S., Rodriguez-Cruces, R., Vos de Wael, R., Neuroscience in Psychiatry Network, C., Bullmore, E. T., & Bernhardt, B. C. (2021). An expanding manifold in transmodal regions characterizes adolescent reconfiguration of structural connectome organization. Elife, 10. 10.7554/eLife.64694

Roumazeilles, L., Lange, F. J., Benn, R. A., Andersson, J. L. R., Bertelsen, M. F., Manger, P. R., Flach, E., Khrapitchev, A. A., Bryant, K. L., Sallet, J., & Mars, R. B. (2022). Cortical Morphology and White Matter Tractography of Three Phylogenetically Distant Primates: Evidence for a Simian Elaboration. Cereb Cortex, 32(8), 1608–1624. 10.1093/cercor/bhab285

Sanides, F. (1969). COMPARATIVE ARCHITECTONICS OF THE NEOCORTEX OF MAMMALS AND THEIR EVOLUTIONARY INTERPRETATION. Annals of the New York Academy of Sciences, 167(1), 404–423. 10.1111/j.1749-6632.1969.tb20459.x

Schilling, K. G., Gao, Y., Christian, M., Janve, V., Stepniewska, I., Landman, B. A., & Anderson, A. W. (2019). A Web-Based Atlas Combining MRI and Histology of the Squirrel Monkey Brain. Neuroinformatics, 17(1), 131–145. 10.1007/s12021-018-9391-z

Schilling, K. G., Gao, Y., Stepniewska, I., Wu, T. L., Wang, F., Landman, B. A., Gore, J. C., Chen, L. M., & Anderson, A. W. (2017). The VALiDATe29 MRI Based Multi-Channel Atlas of the Squirrel Monkey Brain. Neuroinformatics, 15(4), 321–331. 10.1007/s12021-017-9334-0

Scott, J. A., Grayson, D., Fletcher, E., Lee, A., Bauman, M. D., Schumann, C. M., Buonocore, M. H., & Amaral, D. G. (2016). Longitudinal analysis of the developing rhesus monkey brain using magnetic resonance imaging: birth to adulthood. Brain Struct Funct, 221(5), 2847–2871. 10.1007/s00429-015-1076-x

Sebenius, I., Warrier, V., Bethlehem, R. A. I., Dear, R., Stauffer, E. M., Gu, Y., Romero-Garcia, R., Seidlitz, J., Bullmore, E., & Morgan, S. (2026). The genetic architecture of cortical similarity networks. Nat Commun, 17(1), 7801. 10.1038/s41467-026-73714-9

Shen, K., Bezgin, G., Schirner, M., Ritter, P., Everling, S., & McIntosh, A. R. (2019). A macaque connectome for large-scale network simulations in TheVirtualBrain. Sci Data, 6(1), 123. 10.1038/s41597-019-0129-z

Taylor, H. P., IV, Huynh, K. M., Thung, K. H., Lin, G., Lyu, W., Lin, W., Ahmad, S., & Yap, P. T. (2026). Functional hierarchy of the human neocortex across the lifespan. Nature, 652(8111), 955–964. 10.1038/s41586-026-10219-x

Theodoni, P., Majka, P., Reser, D. H., Wojcik, D. K., Rosa, M. G. P., & Wang, X. J. (2022). Structural Attributes and Principles of the Neocortical Connectome in the Marmoset Monkey. Cereb Cortex, 32(1), 15–28. 10.1093/cercor/bhab191

Tian, X., Chen, Y., Majka, P., Szczupak, D., Perl, Y. S., Yen, C. C., Tong, C., Feng, F., Jiang, H., Glen, D., Deco, G., Rosa, M. G. P., Silva, A. C., Liang, Z., & Liu, C. (2022). An integrated resource for functional and structural connectivity of the marmoset brain. Nat Commun, 13(1), 7416. 10.1038/s41467-022-35197-2

Toga, A. W., & Thompson, P. M. (2003). Mapping brain asymmetry. Nature Reviews Neuroscience, 4(1), 37–48. 10.1038/nrn1009

Tong, C., Liu, C., Zhang, K., Bo, B., Xia, Y., Yang, H., Feng, Y., & Liang, Z. (2022). Multimodal analysis demonstrating the shaping of functional gradients in the marmoset brain. Nat Commun, 13(1), 6584. 10.1038/s41467-022-34371-w

Valk, S. L., Xu, T., Margulies, D. S., Masouleh, S. K., Paquola, C., Goulas, A., Kochunov, P., Smallwood, J., Yeo, B. T. T., Bernhardt, B. C., & Eickhoff, S. B. (2020). Shaping brain structure: Genetic and phylogenetic axes of macroscale organization of cortical thickness. Science Advances, 6(39), eabb3417. 10.1126/sciadv.abb3417

Van Essen, D. C., Donahue, C. J., Coalson, T. S., Kennedy, H., Hayashi, T., & Glasser, M. F. (2019). Cerebral cortical folding, parcellation, and connectivity in humans, nonhuman primates, and mice. Proc Natl Acad Sci U S A, 116(52), 26173–26180. 10.1073/pnas.1902299116

Van Essen, D. C., Smith, S. M., Barch, D. M., Behrens, T. E., Yacoub, E., Ugurbil, K., & Consortium, W. U.-M. H. (2013). The WU-Minn Human Connectome Project: an overview. Neuroimage, 80, 62–79. 10.1016/j.neuroimage.2013.05.041

Vos de Wael, R., Benkarim, O., Paquola, C., Lariviere, S., Royer, J., Tavakol, S., Xu, T., Hong, S. J., Langs, G., Valk, S., Misic, B., Milham, M., Margulies, D., Smallwood, J., & Bernhardt, B. C. (2020). BrainSpace: a toolbox for the analysis of macroscale gradients in neuroimaging and connectomics datasets. Commun Biol, 3(1), 103. 10.1038/s42003-020-0794-7

Vos de Wael, R., Royer, J., Tavakol, S., Wang, Y., Paquola, C., Benkarim, O., Eichert, N., Lariviere, S., Xu, T., Misic, B., Smallwood, J., Valk, S. L., & Bernhardt, B. C. (2021). Structural Connectivity Gradients of the Temporal Lobe Serve as Multiscale Axes of Brain Organization and Cortical Evolution. Cereb Cortex, 31(11), 5151–5164. 10.1093/cercor/bhab149

Wan, B., Bayrak, S., Xu, T., Schaare, H. L., Bethlehem, R. A. I., Bernhardt, B. C., & Valk, S. L. (2022). Heritability and cross-species comparisons of human cortical functional organization asymmetry. Elife, 11. 10.7554/eLife.77215

Wang, J., Zuo, Z., Xie, S., Miao, Y., Ma, Y., Zhao, X., & Jiang, T. (2018). Parcellation of Macaque Cortex with Anatomical Connectivity Profiles. Brain Topogr, 31(2), 161–173. 10.1007/s10548-017-0576-9

Wang, Y., Cheng, L., Li, D., Lu, Y., Wang, C., Wang, Y., Gao, C., Wang, H., Erichsen, C. T., Vanduffel, W., Hopkins, W. D., Sherwood, C. C., Jiang, T., Chu, C., & Fan, L. (2025). The Chimpanzee Brainnetome Atlas reveals distinct connectivity and gene expression profiles relative to humans. Innovation (Camb), 6(2), 100755. 10.1016/j.xinn.2024.100755

Wang, Y., Eichert, N., Paquola, C., Rodriguez-Cruces, R., DeKraker, J., Royer, J., Cabalo, D. G., Auer, H., Ngo, A., Leppert, I. R., Tardif, C. L., Rudko, D. A., Leech, R., Amunts, K., Valk, S. L., Smallwood, J., Evans, A. C., & Bernhardt, B. C. (2025). Multimodal gradients unify local and global cortical organization. Nat Commun, 16(1), 3911. 10.1038/s41467-025-59177-4

Xu, T., Nenning, K. H., Schwartz, E., Hong, S. J., Vogelstein, J. T., Goulas, A., Fair, D. A., Schroeder, C. E., Margulies, D. S., Smallwood, J., Milham, M. P., & Langs, G. (2020). Cross-species functional alignment reveals evolutionary hierarchy within the connectome. Neuroimage, 223, 117346. 10.1016/j.neuroimage.2020.117346

Yushkevich, P. A., Piven, J., Hazlett, H. C., Smith, R. G., Ho, S., Gee, J. C., & Gerig, G. (2006). User-guided 3D active contour segmentation of anatomical structures: Significantly improved efficiency and reliability. Neuroimage, 31(3), 1116–1128. 10.1016/j.neuroimage.2006.01.015

