## Supplementary Information for "Shared Macroscale Cortical Hierarchical Organization and Evolutionary Divergence in Primate Structural Connectomes"

This Supplementary information contains

Materials and methods

Supplementary Figures S1-S24

References

### **Materials and methods**

#### **Primate datasets and MRI acquisition**

##### **Squirrel monkey data**

Data from 15 adult female squirrel monkeys (*Saimiri sciureus*) were obtained from the publicly available SAIMIRI Brain Mapping resource provided by the Disconnectome Project (Orset et al., 2023). The dataset consisted of high-resolution, multishell diffusion-weighted MRI data acquired on a Bruker BioSpec 11.7 T MRI system. All experimental procedures were approved by the Regional Ethics Committee for Animal Experimentation, CEEA Charles Darwin, under project authorization APAFIS #21086-2019061415485300. The present study involved only secondary analysis of previously acquired data, and no additional animal experiments were conducted.

Diffusion-weighted images were collected using a three-dimensional segmented echo-planar imaging sequence with the following parameters: TR = 200 ms, TE = 24 ms, field of view = 64 × 64 × 51.2 mm³, matrix size = 160 × 160 × 128, and an isotropic spatial resolution of 0.4 mm. The multishell acquisition included $b$-values of 300, 1,000, and 2,000 s/mm², with a total of 100 non-collinear diffusion-encoding directions. Corresponding non-diffusion-weighted images, $b$-value files, and diffusion-gradient vectors were also provided with the dataset (Orset et al., 2023).

##### **Marmoset data**

Data from 24 common marmosets (*Callithrix jacchus*) were selected from the publicly available in vivo diffusion MRI dataset released through the Marmoset Brain Mapping Project (Tian et al., 2022). This resource combines resting-state functional MRI, neuronal tracing, and diffusion MRI data acquired at multiple spatial resolutions. All imaging data used in the present study had been collected previously, and no additional animal experiments were performed. The original experimental procedures complied with the animal-welfare policies of the participating institutions and were approved by the relevant Animal Care and Use Committees at the Institute of Neuroscience, Chinese Academy of Sciences, and the National Institute of Neurological Disorders and Stroke, National Institutes of Health. Before imaging, the animals completed an acclimatization protocol and were accustomed to lying in the sphinx position in an MRI-compatible cradle.

Diffusion-weighted images were acquired on a 7 T horizontal-bore Bruker MRI scanner using a two-dimensional diffusion-weighted spin-echo echo-planar imaging sequence. The acquisition parameters were TR = 5.1 s, TE = 38 ms, 88 segments, a field of view of 36 × 28 mm², a matrix size of 72 × 56, and a slice thickness of 0.5 mm. Two datasets with opposite phase-encoding directions, referred to as blip-up and blip-down, were collected. Each phase-encoding acquisition comprised 8 images at b = 0 s/mm^2^, 64 images at b = 2400 s/mm^2^, and 128 images at b = 4800 s/mm^2^, resulting in 400 diffusion-weighted volumes in total (Tian et al., 2022). The multishell diffusion directions were generated using a Q-shell sampling scheme, and the acquisition lasted approximately 34 min.

##### **Macaque data**

Data from 8 adult male rhesus macaques were selected from the publicly available TheVirtualBrain Macaque MRI dataset (Shen et al., 2019). The complete dataset originally comprised nine animals, including 8 rhesus macaques (*Macaca mulatta*) and 1 cynomolgus macaque (*Macaca fascicularis*). Eight diffusion MRI datasets that were available and passed quality control were included in the present study for structural connectome construction and gradient analyses. All surgical and experimental procedures were approved by the Animal Use Subcommittee of the University of Western Ontario Council on Animal Care and were conducted in accordance with the guidelines of the Canadian Council on Animal Care. No additional animal experiments were performed in the present study.

The animals were lightly anesthetized before scanning, and anesthesia was maintained with 1–1.5% isoflurane during image acquisition. MRI data were collected on a 7 T Siemens MAGNETOM head scanner equipped with a custom-built radiofrequency coil optimized for the nonhuman primate head. Two diffusion-weighted scans with opposite superior–inferior phase-encoding directions were acquired for each animal at 1-mm isotropic resolution. A two-dimensional echo-planar imaging diffusion sequence was used for some animals, whereas a multiband echo-planar imaging sequence was used for the remaining animals. All diffusion scans were acquired with 64 diffusion-encoding directions at b = 1000 s/mm^2^ and included 24 slices. A three-dimensional T1-weighted structural image was also collected for each animal with 128 slices and a spatial resolution of 0.5 mm isotropic (Shen et al., 2019).

##### **Chimpanzee data**

Data from 46 adult chimpanzees (*Pan troglodytes*; 18 males) were available from the National Chimpanzee Brain Resource (Chen et al., 2013). The scans had been collected at the Emory National Primate Research Center using a 3 T MRI system, with anesthesia maintained by propofol infusion at 10 mg/kg/h. The original procedures were reviewed and approved by the Emory National Primate Research Center and the Emory University Institutional Animal Care and Use Committee (IACUC; protocol YER-2001206). All imaging sessions were completed by the end of 2012, before the introduction of the 2015 U.S. Fish and Wildlife Service and National Institutes of Health regulations concerning research involving chimpanzees. The current study relied exclusively on previously acquired data, and no additional chimpanzee imaging was performed.

T1-weighted images were collected at a spatial resolution of 0.7 × 0.7 × 1.0 mm³. Diffusion-weighted data were acquired with a single-shot spin-echo echo-planar imaging sequence using 60 diffusion-encoding directions at b = 1000 s/mm^2^ (TR = 5900 ms, TE = 86 ms, 41 contiguous slices, and 1.8-mm isotropic resolution). Repeated diffusion acquisitions with opposite left-to-right phase-encoding polarity were obtained for susceptibility-distortion correction. Five non-diffusion-weighted images ($b=0\text{ }s/mm^{2}$) with matching acquisition parameters were collected for each diffusion-weighted repeat.

##### **Human data**

Data from 40 healthy adult participants (17 males) were available from the S1200 release of the Human Connectome Project (HCP) (Van Essen et al., 2013). The selected individuals corresponded to the same cohort used in the development of the Human Brainnetome Atlas. All datasets included in the present analysis had satisfied the quality-control and quality-assurance criteria established by the HCP (Glasser et al., 2013; Van Essen et al., 2013).

Detailed MRI acquisition procedures have been reported previously. Briefly, imaging was performed on a Siemens 3 T Skyra scanner equipped with a 32-channel head coil. T1-weighted images were collected using a three-dimensional MPRAGE sequence with the following parameters: TR = 2400 ms, TE = 2.14 ms, flip angle = 8°, field of view = 224 × 320 mm², and 0.7-mm isotropic resolution. Diffusion-weighted images were acquired using a single-shot two-dimensional spin-echo multiband echo-planar imaging sequence (TR = 5520 ms, TE = 89.5 ms, flip angle = 78°, field of view = 210 × 180 mm², and 1.25-mm isotropic resolution). The diffusion protocol comprised three shells with b-values of 1000, 2000, and 3000 s/mm², using three gradient tables each acquired with both phase-encoding polarities. Each run included approximately 90 diffusion-weighted volumes across the three shells and six non-diffusion-weighted (b = 0 s/mm²) volumes. The WU-Minn Human Connectome Project procedures were approved by the Washington University Institutional Review Board, and all participants provided written informed consent before participation (Van Essen et al., 2013).

#### **Anatomical standardization and cortical parcellation**

Before structural connectome reconstruction, anatomical images were transformed into standardized reference spaces and cortical regions were defined using established anatomical and connectivity-informed parcellation strategies. Because cortical folding patterns and regional anatomical organization vary across primate species, each dataset was processed within its corresponding stereotaxic reference space to ensure accurate anatomical registration and cortical region definition.

Individual anatomical images were registered to species-specific reference templates to establish a common anatomical space within each species. The templates included the VALiDATe29 template for squirrel monkeys (Schilling et al., 2017), the multimodal MRI-based marmoset brain template (Liu et al., 2018), the NMT v2.0 template for macaques (Jung et al., 2021; Seidlitz et al., 2018), the ChimpYerkes29 template for chimpanzees (Donahue et al., 2018), and the MNI152 template for humans (Grabner et al., 2006). These species-specific reference spaces accommodated differences in cortical folding patterns and regional anatomical organization across primates.

Registration was performed using FSL (Jenkinson et al., 2012). Individual T1-weighted anatomical images were initially aligned to their corresponding reference templates using affine registration, followed by nonlinear registration based on diffusion-derived fractional anisotropy (FA) images to improve white-matter correspondence. The resulting forward and inverse transformations between native diffusion space and species-specific template space were incorporated into subsequent probabilistic tractography. Specifically, tractography was conducted in each individual’s native diffusion space using native fiber-orientation distributions and brain masks, while regions of interest and the reference space were defined in the corresponding species-specific template space and mapped between spaces during tracking.

Cortical regions of interest were defined using established cortical parcellation frameworks. For squirrel monkeys, a connectivity-informed whole-brain atlas was generated using an anatomical tractography-based parcellation strategy. Initial cortical and subcortical regions were delineated according to previously described anatomical organization and major sulcal and gyral patterns, and were subsequently refined using the Automatic Tractography-based Parcellation Pipeline (ATPP). This framework enables regional subdivision based on tractography-derived connectivity profiles and has been widely used for connectivity-informed brain atlas construction (Li et al., 2017).

For the remaining datasets, previously established cortical atlases were adopted. The marmoset cortex was defined using the connectivity-based Marmoset Brain Mapping (MBM) cortical parcellatio (Liu et al., 2018). The macaque cortex was defined using the Macaque Brainnetome Atlas (Lu et al., 2024), the chimpanzee cortex was defined using the Chimpanzee Brainnetome Atlas (Wang et al., 2025), and the human cortex was defined using the Brainnetome Atlas (Fan et al., 2016). Brainnetome atlases employ connectivity-informed parcellation strategies that integrate anatomical organization with diffusion-derived connectivity patterns to define cortical regions (Fan et al., 2016).

For the cross-species connectome and gradient analyses, all parcellations were restricted to cortical regions and were used to define nodes for subsequent tractography-based structural connectivity reconstruction. Structural connectivity matrices were constructed based on these cortical regions and subsequently used for structural connectivity gradient analyses.

#### **Tractography parameters and parcellation evaluation**

Probabilistic tractography was performed using FSL's probtrackx2 to characterize the whole-brain structural connectivity profiles of individual voxels within each initial ROI. For each seed voxel, 5,000 streamline samples were generated, with a maximum of 2,000 steps per sample and a step length of 0.5 mm. The curvature threshold was set to 0.2, and the subsidiary fiber volume-fraction threshold was set to 0.01. Loop checking was enabled to prevent streamlines from revisiting previously traversed locations. The minimum streamline-length threshold was set to 0 mm, and streamline initialization was restricted to the center of each seed voxel (sampling radius = 0 mm). These parameters were consistently applied across all 15 squirrel monkeys. The same tractography parameter settings were also used for individual structural connectome reconstruction across all five primate species.

The resulting voxel-wise whole-brain connectivity profiles were used to construct ROI-specific connectivity matrices. A cross-correlation matrix was then calculated to quantify the pairwise similarity between the connectivity profiles of all seed voxels within each ROI, with each matrix element representing the correlation between the connectivity profiles of a pair of voxels. Normalized-cut spectral clustering was subsequently applied to the cross-correlation matrices to identify subdivisions with similar structural connectivity patterns. Candidate solutions with different numbers of clusters (k = 2–20) were evaluated for each initial ROI. This procedure followed established connectivity-based parcellation frameworks used in previous Brainnetome atlas studies (Fan et al., 2016; Li et al., 2017; Lu et al., 2024; Wang et al., 2025).

The quality of candidate parcellations was evaluated using complementary measures of clustering validity, reproducibility, and topological consistency. Clustering validity was assessed using averaged silhouette values at both group and individual levels. Split-half reproducibility was evaluated by randomly dividing the 15 subjects into two groups and comparing their respective maximum probability maps (MPMs) using the Dice coefficient, normalized mutual information (NMI), and Cramer's V. This random-split procedure was repeated 100 times, and the mean consistency values were calculated across repetitions. Topological distance (TpD) was used to assess the consistency of topological arrangements between corresponding regions in the two hemispheres, with lower values indicating greater topological correspondence. The final number of clusters for each ROI was determined by jointly considering these quantitative evaluation measures, together with anatomical plausibility and spatial continuity. The candidate parcellation solutions and their corresponding evaluation results for all 22 initial ROIs are presented in Supplementary Figs. S1–S22.

#### **Robustness analyses of hemispheric asymmetry**

To examine the robustness of the observed hemispheric asymmetry patterns, we additionally calculated a normalized asymmetry index (*AI_norm_*), which accounts for the combined gradient scores of both hemispheres (Wan et al., 2022). Because gradient scores can take both positive and negative values, a positive offset was applied before normalization to ensure strictly positive values in both hemispheres, thereby preventing zero or negative denominators and preserving the directionality of the asymmetry index. This offset was determined separately for G1 within each species based on the minimum gradient value across all subjects, cortical regions, and both hemispheres. A small positive margin, defined as 10⁻⁶ times the maximum absolute gradient value within the corresponding species and gradient, was added to ensure strictly positive values. The same offset was applied to both hemispheres and all subjects for G1 within each species.

The *AI_norm_* was calculated as the difference between the shifted left- and right-hemisphere gradient scores divided by their sum. Regional asymmetry was assessed across subjects using two-sided one-sample t-tests, followed by false discovery rate (FDR) correction across cortical regions within each species. The resulting spatial distributions of normalized asymmetry are presented in Supplementary Fig. S23. To further evaluate the correspondence between the original and normalized asymmetry measures, we calculated Spearman rank correlations across cortical regions using their respective across-subject mean values separately for each species (Supplementary Fig. S24).

### **Supplementary figures**

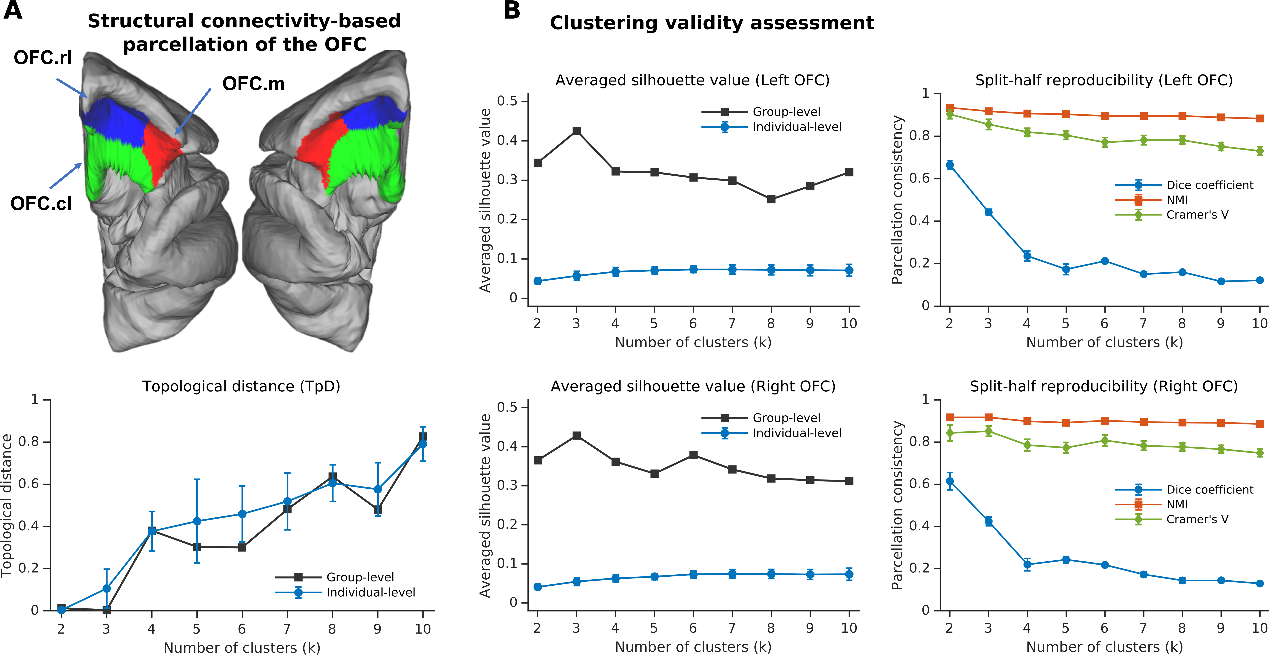

**Fig. S1** **|** Parcellation of the Orbitofrontal Cortex (OFC). (A) Connectivity-based parcellation of the OFC. (B) Clustering validation for the parcellation of the OFC. k = 3 was chosen as the final solution.

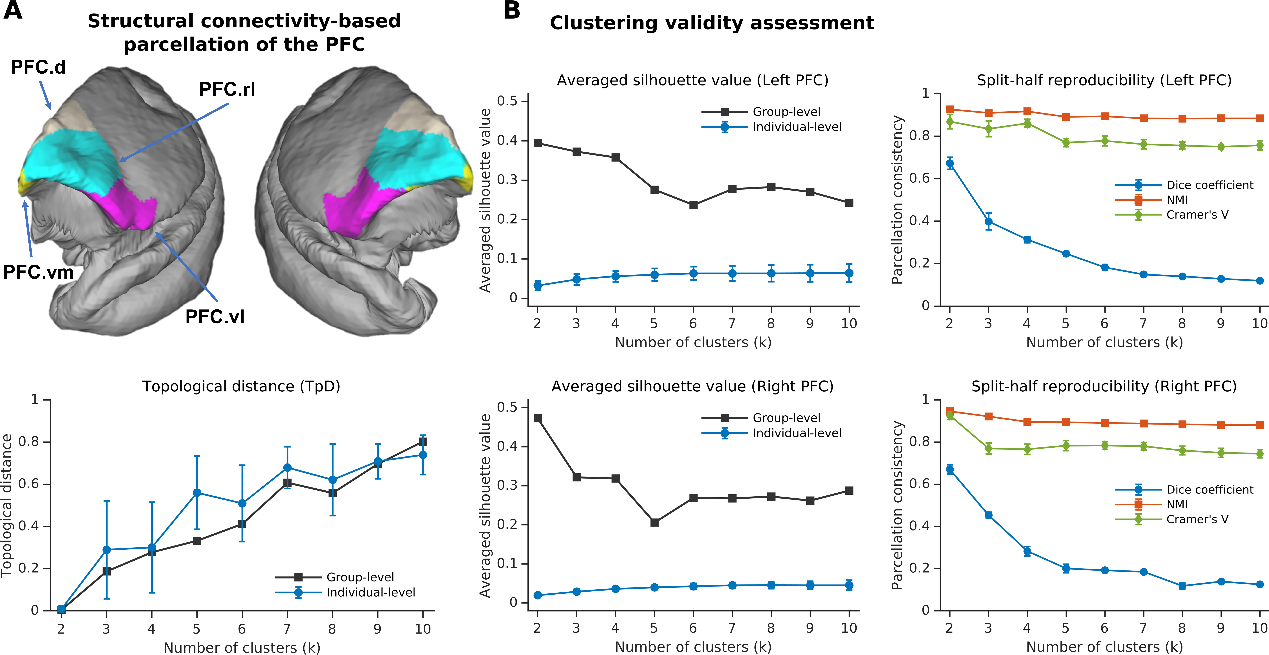

**Fig. S2** **|** Parcellation of the Prefrontal Cortex (PFC). (A) Connectivity-based parcellation of the PFC. (B) Clustering validation for the parcellation of the PFC. k = 4 was chosen as the final solution.

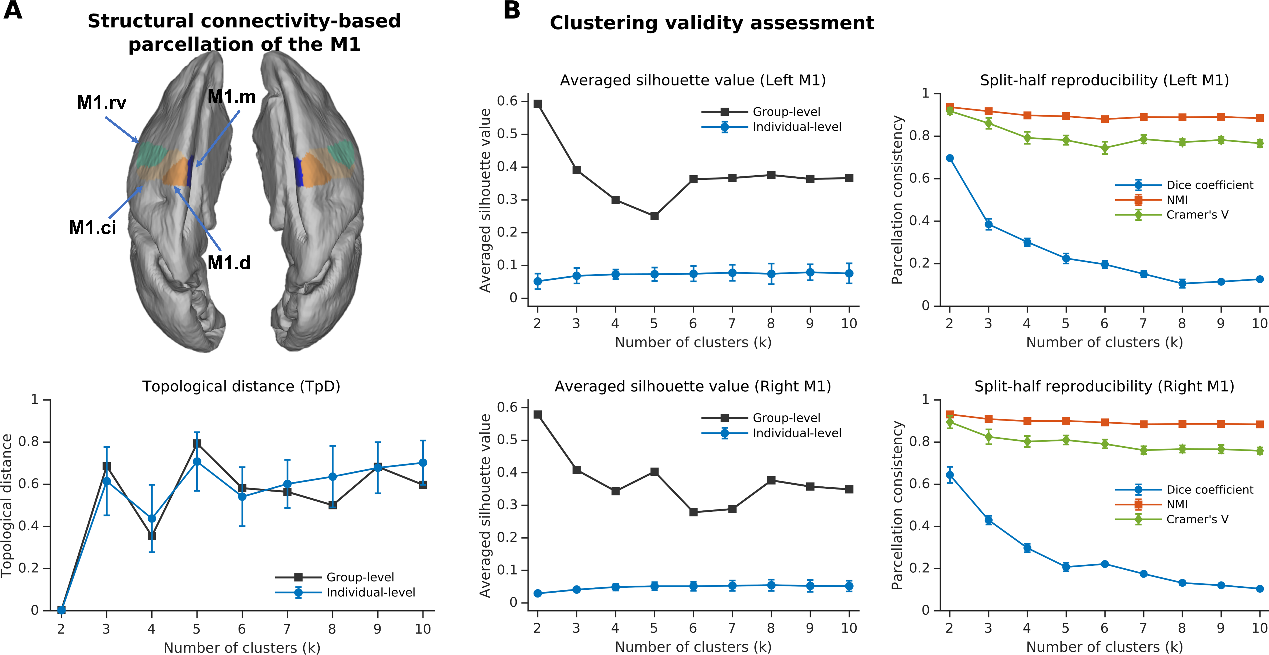

**Fig. S3** **|** Parcellation of the Primary Motor Cortex (M1). (A) Connectivity-based parcellation of the M1. (B) Clustering validation for the parcellation of the M1. k = 4 was chosen as the final solution.

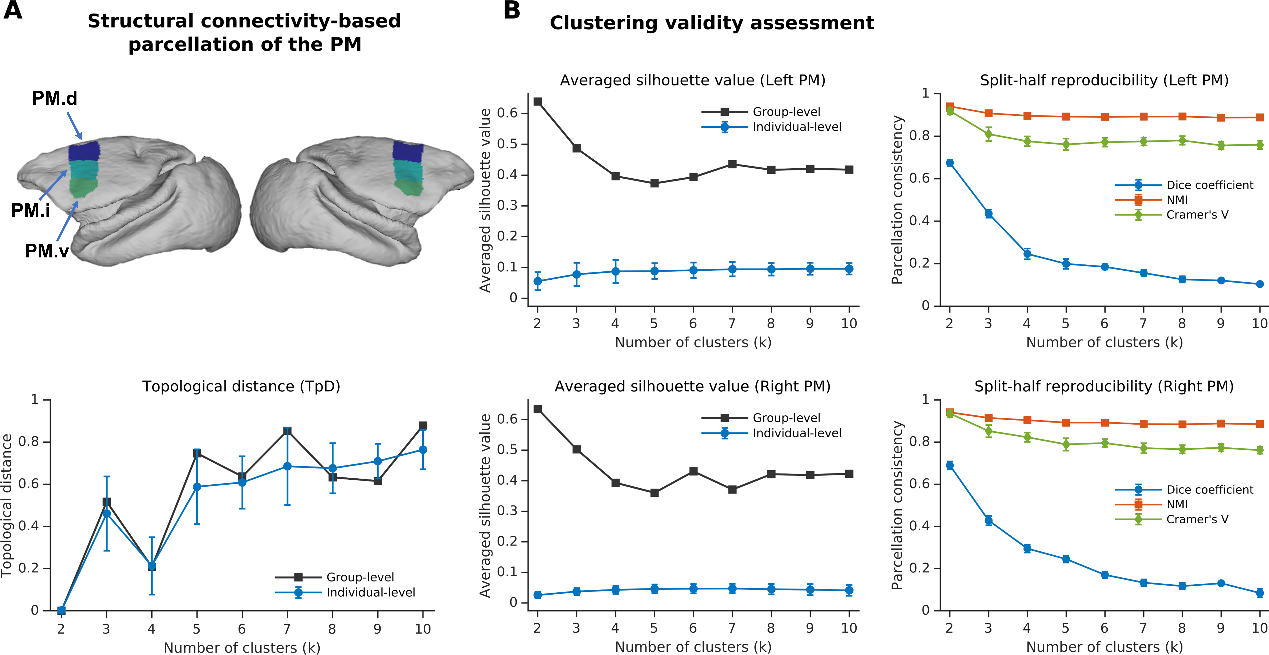

**Fig. S4** **|** Parcellation of the Premotor Cortex (PM). (A) Connectivity-based parcellation of the PM. (B) Clustering validation for the parcellation of the PM. k = 3 was chosen as the final solution.

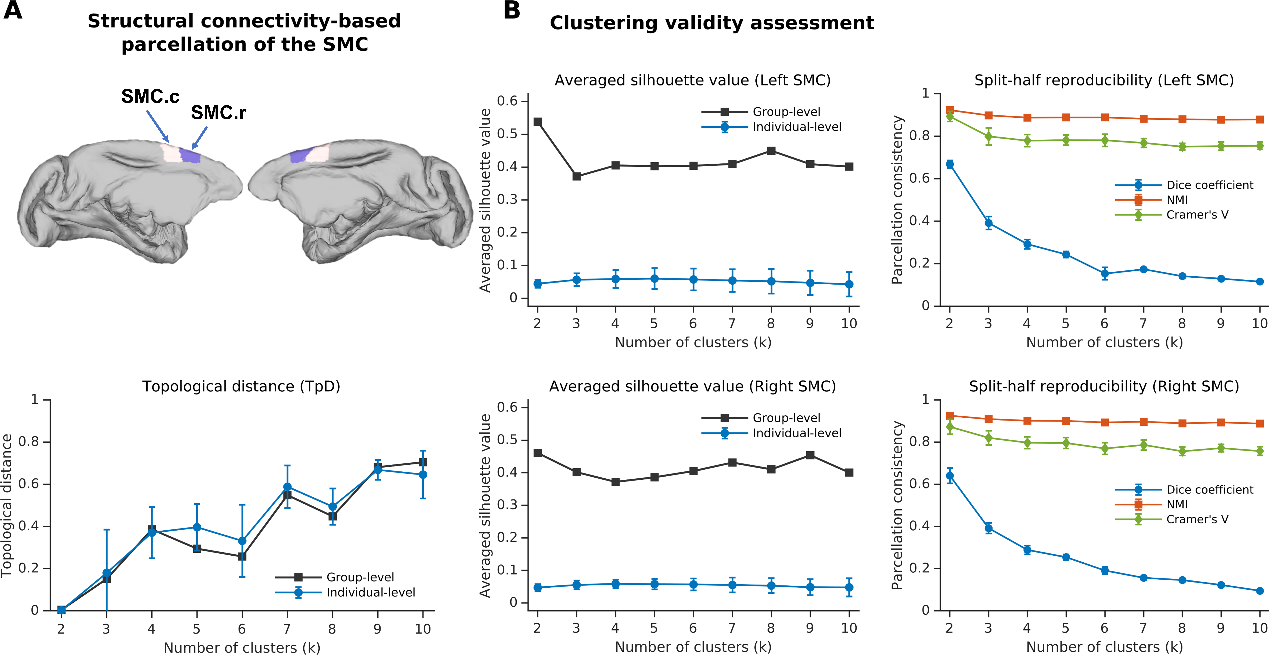

**Fig. S5** **|** Parcellation of the Supplementary Motor Cortex (SMC). (A) Connectivity-based parcellation of the SMC. (B) Clustering validation for the parcellation of the SMC. k = 2 was chosen as the final solution.

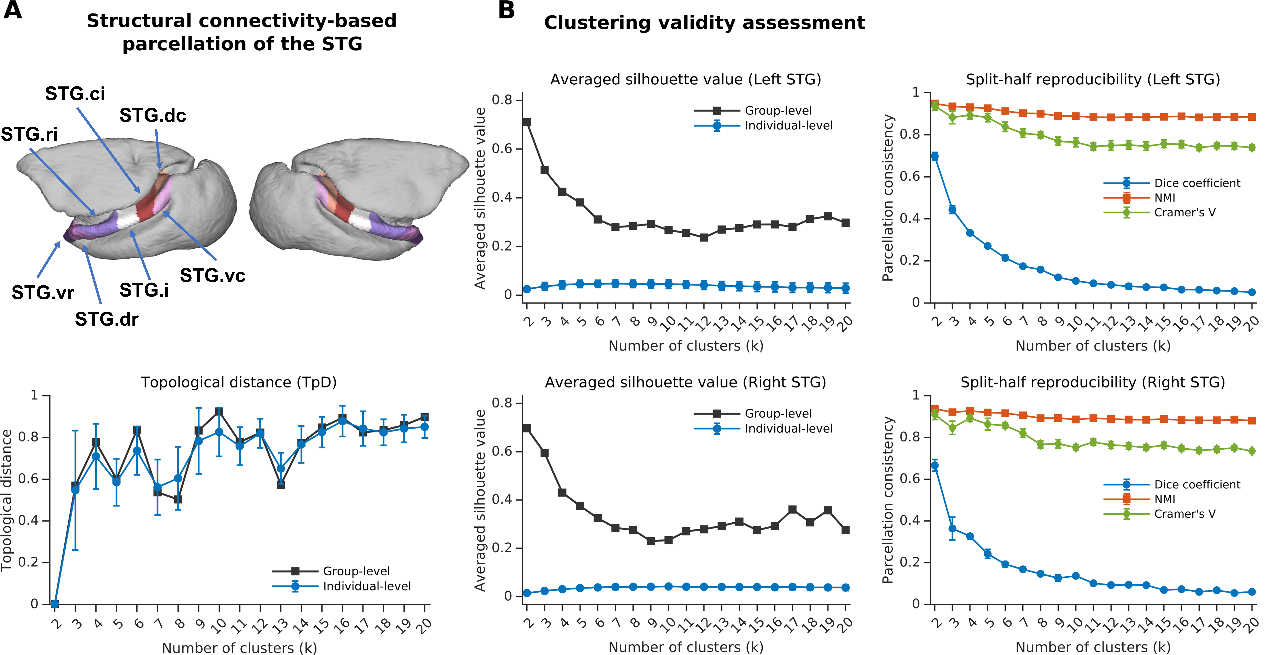

**Fig. S6** **|** Parcellation of the Superior Temporal Gyrus (STG). (A) Connectivity-based parcellation of the STG. (B) Clustering validation for the parcellation of the STG. k = 7 was chosen as the final solution.

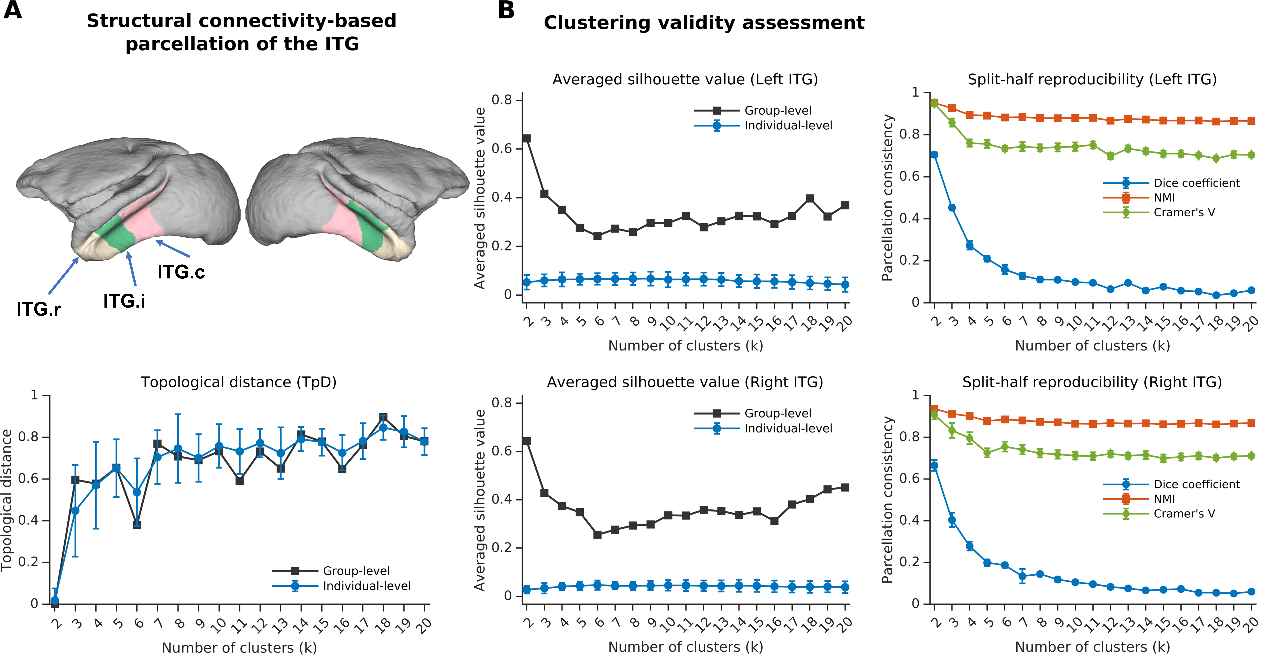

**Fig. S7** **|** Parcellation of the Inferior Temporal Gyrus (ITG). (A) Connectivity-based parcellation of the ITG. (B) Clustering validation for the parcellation of the ITG. k = 3 was chosen as the final solution.

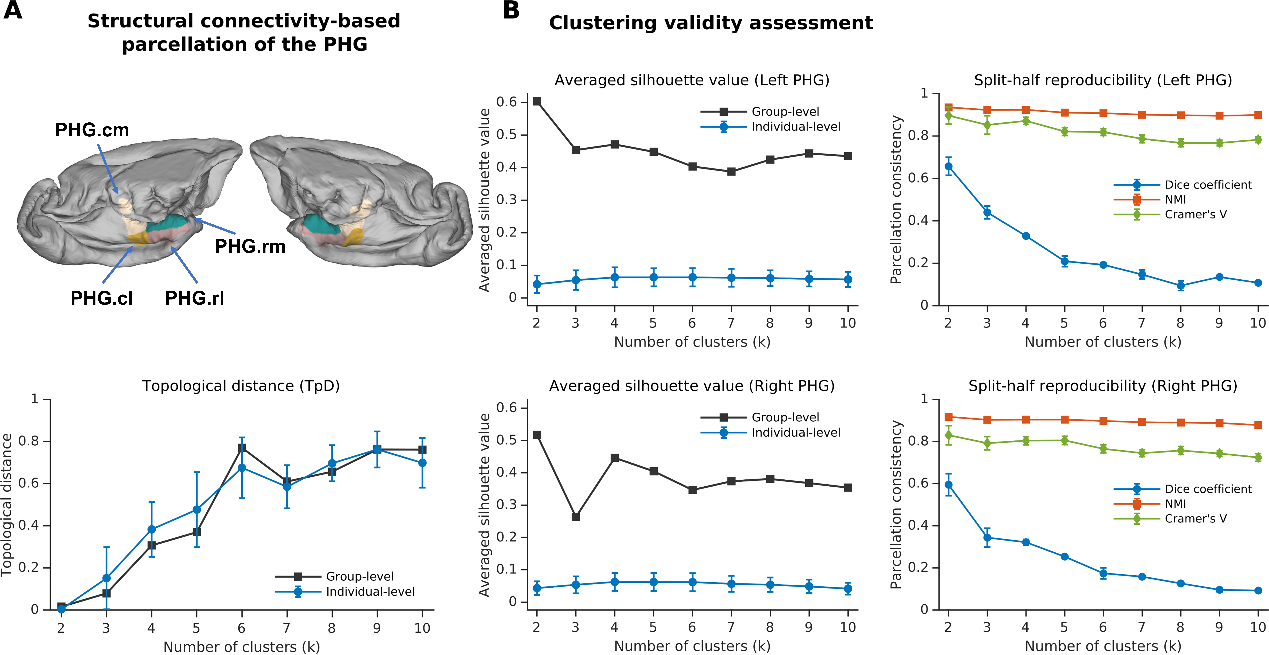

**Fig. S8** **|** Parcellation of the Parahippocampal Gyrus (PHG). (A) Connectivity-based parcellation of the PHG. (B) Clustering validation for the parcellation of the PHG. k = 4 was chosen as the final solution.

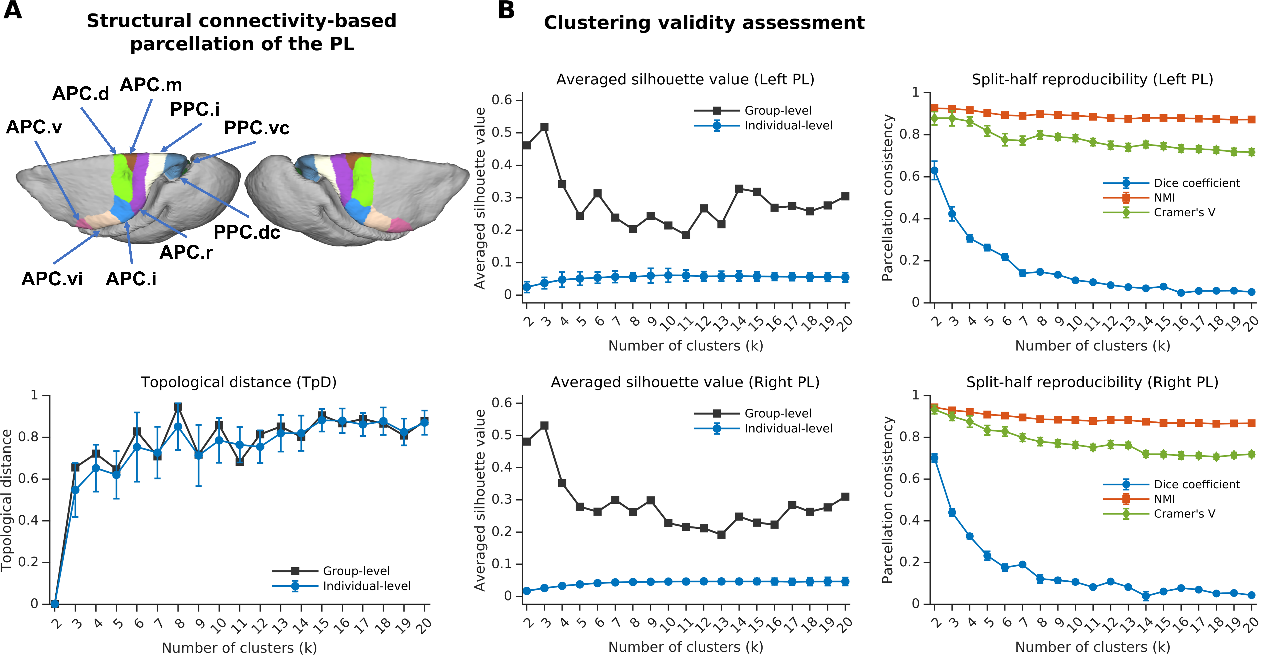

**Fig. S9** **|** Parcellation of the Parietal Lobe (PL). (A) Connectivity-based parcellation of the PL. (B) Clustering validation for the parcellation of the PL. k = 9 was chosen as the final solution.

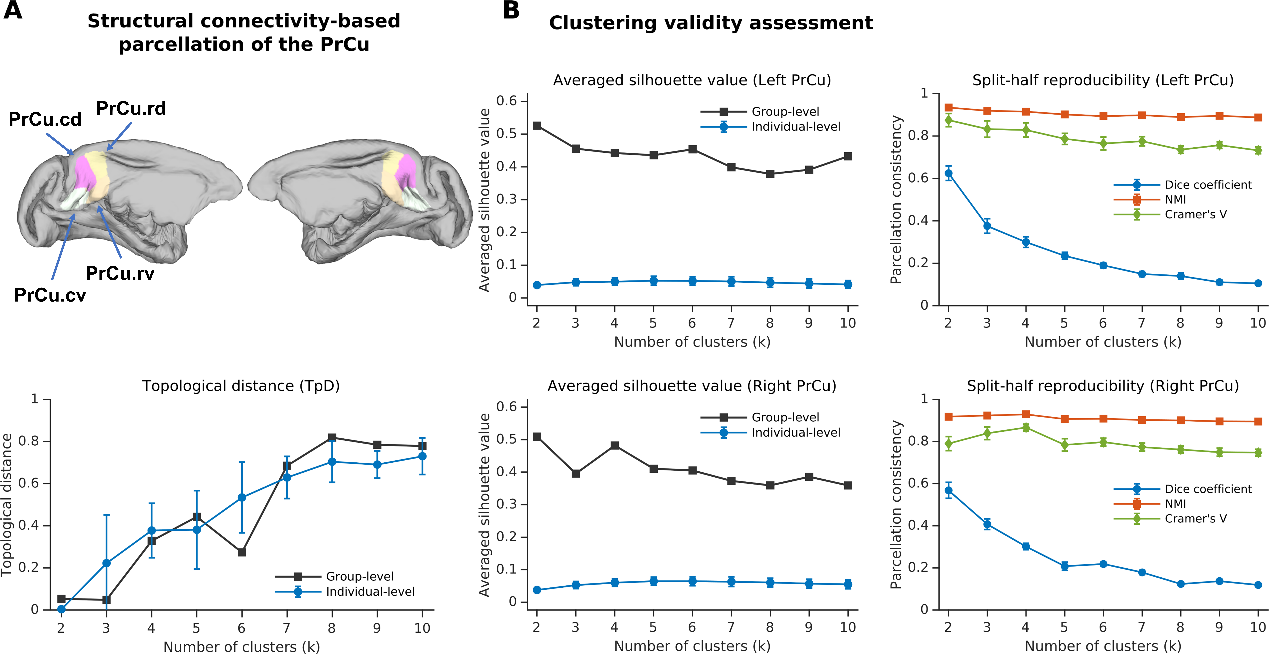

**Fig. S10** **|** Parcellation of the Precuneus (PrCu). (A) Connectivity-based parcellation of the PrCu. (B) Clustering validation for the parcellation of the PrCu. k = 4 was chosen as the final solution.

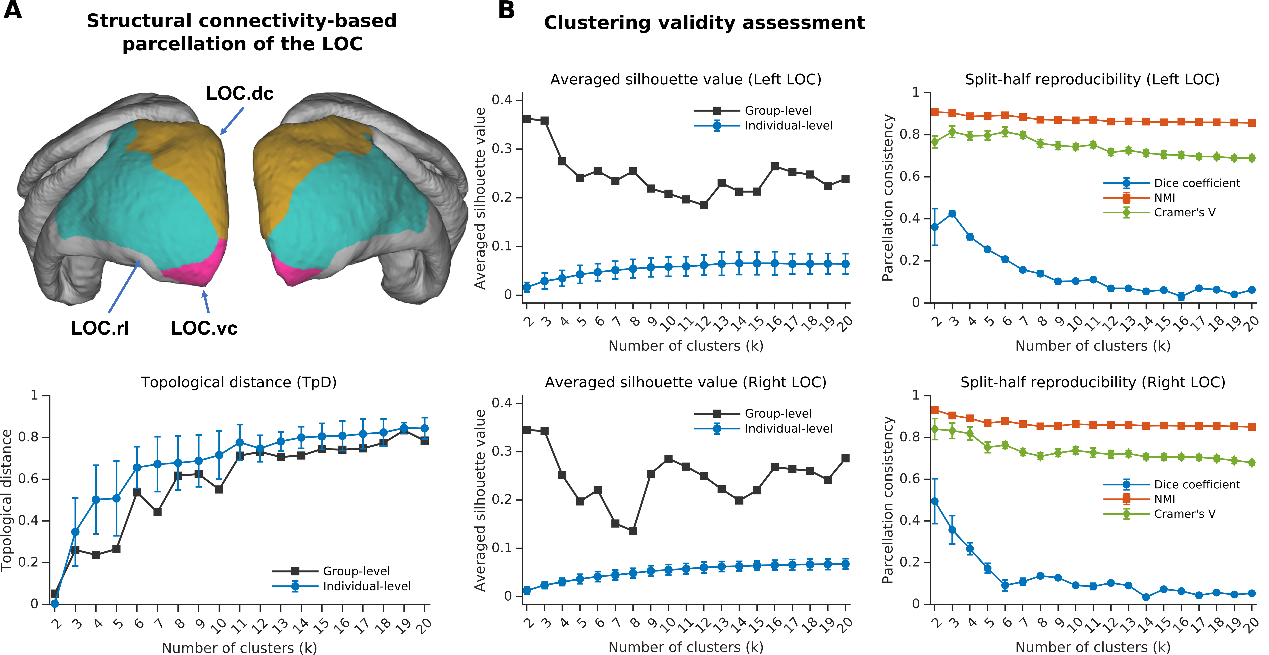

**Fig. S11** **|** Parcellation of the Lateral Occipital Cortex (LOC). (A) Connectivity-based parcellation of the LOC. (B) Clustering validation for the parcellation of the LOC. k = 3 was chosen as the final solution.

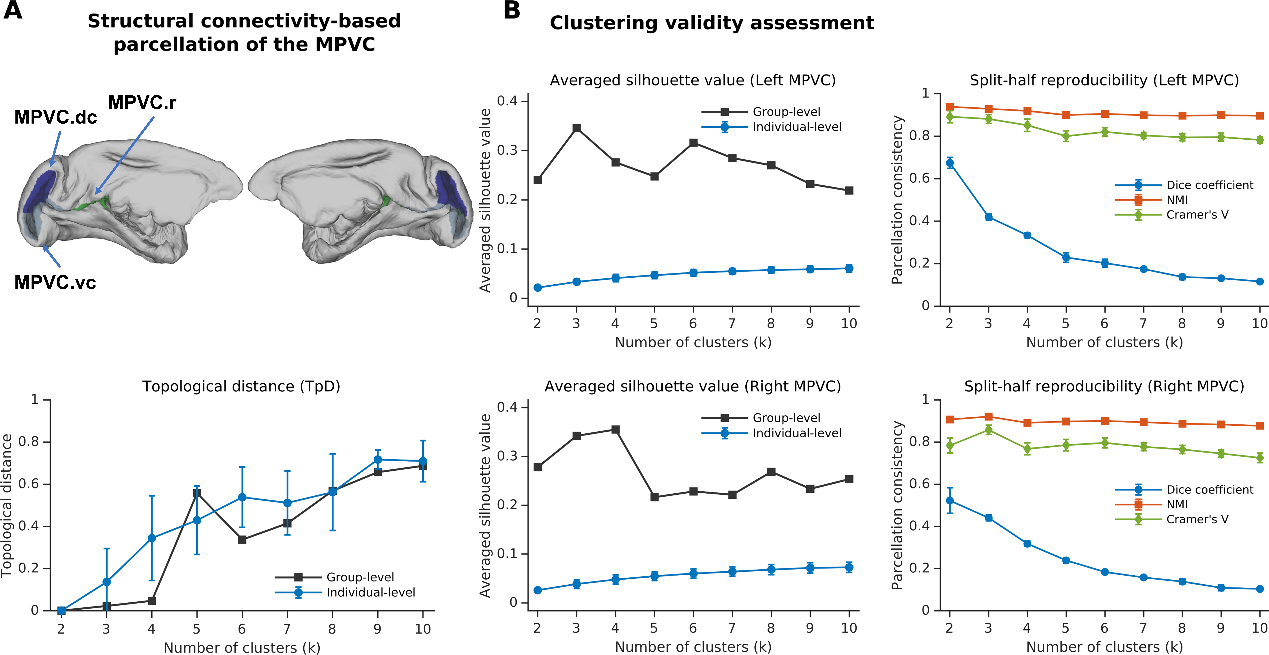

**Fig. S12** **|** Parcellation of the Medial Primary Visual Cortex (MPVC). (A) Connectivity-based parcellation of the MPVC. (B) Clustering validation for the parcellation of the MPVC. k = 3 was chosen as the final solution.

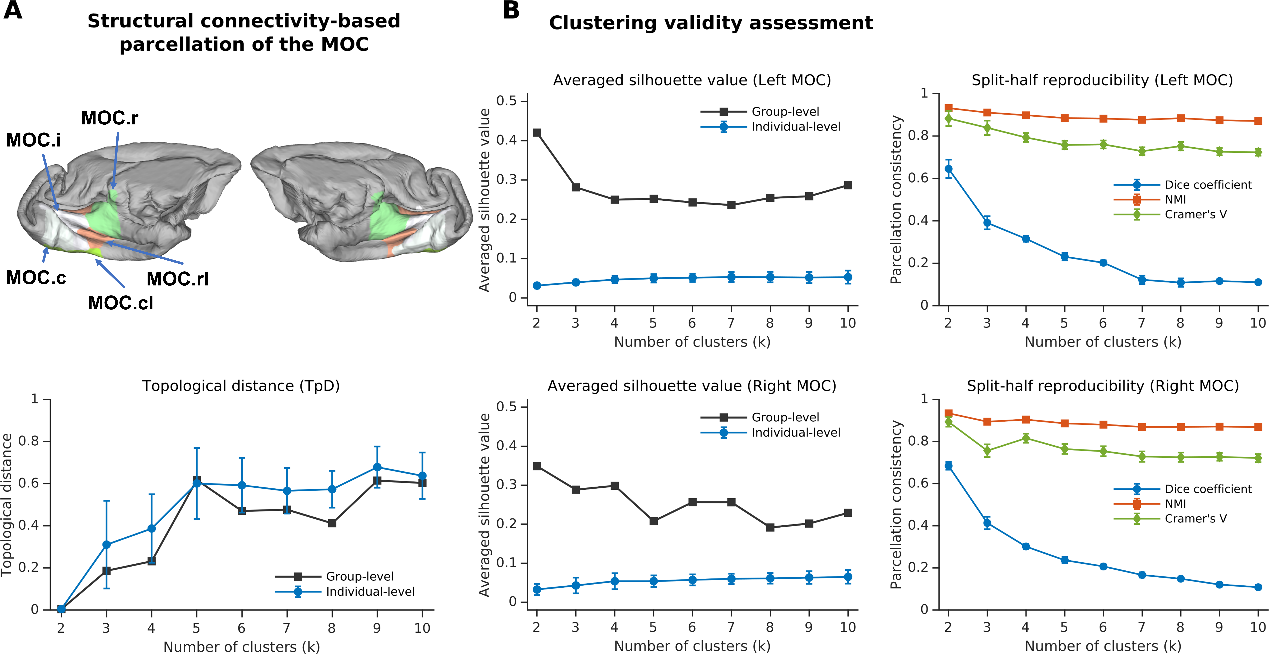

**Fig. S13** **|** Parcellation of the Medial Occipital Cortex (MOC). (A) Connectivity-based parcellation of the MOC. (B) Clustering validation for the parcellation of the MOC. k = 5 was chosen as the final solution.

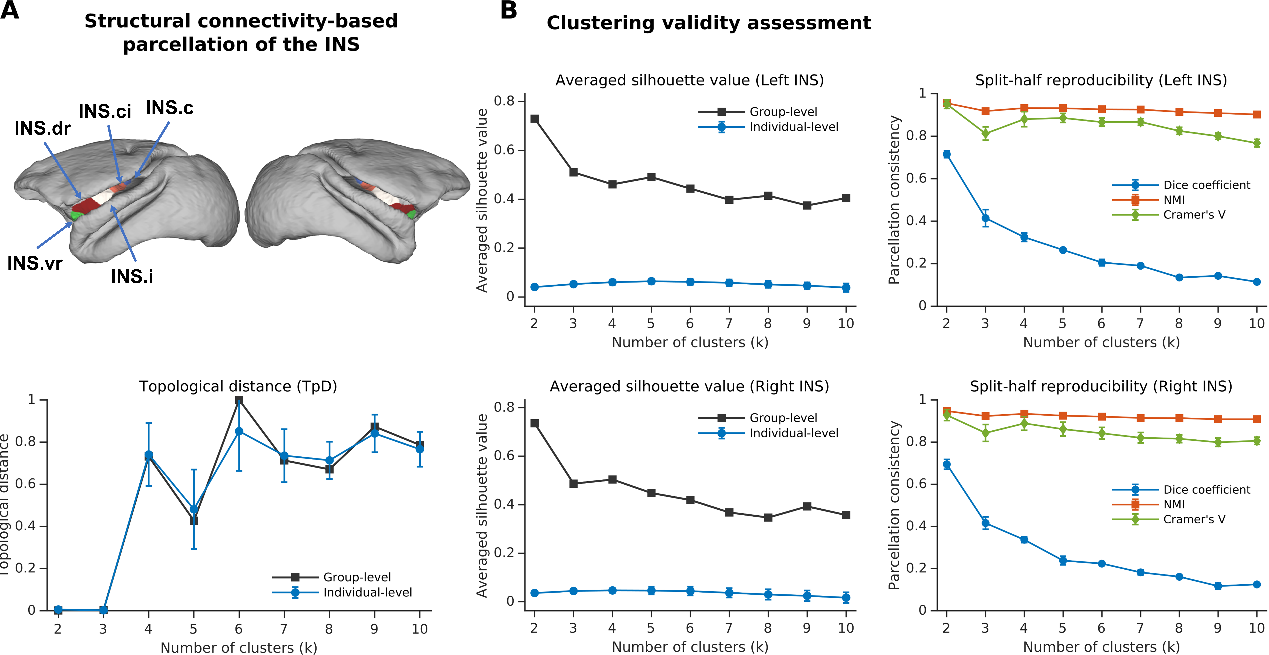

**Fig. S14** **|** Parcellation of the Insular Cortex (INS). (A) Connectivity-based parcellation of the INS. (B) Clustering validation for the parcellation of the INS. k = 5 was chosen as the final solution.

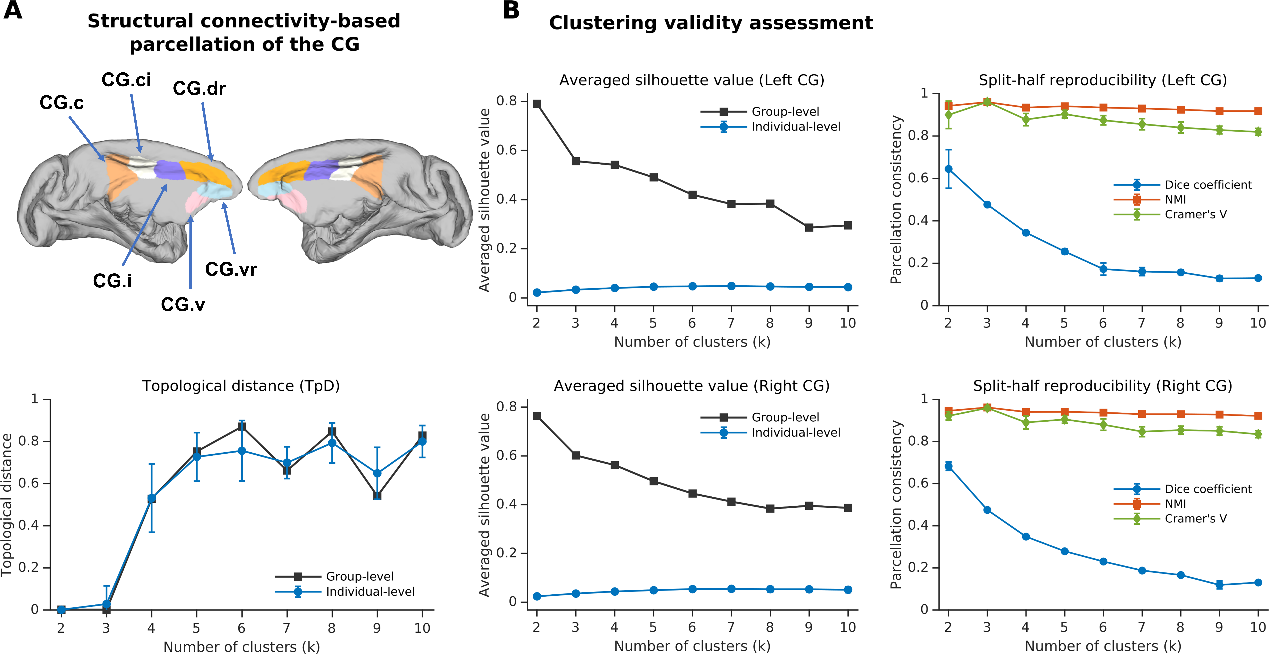

**Fig. S15** **|** Parcellation of the Cingulate Cortex (CG). (A) Connectivity-based parcellation of the CG. (B) Clustering validation for the parcellation of the CG. k = 6 was chosen as the final solution.

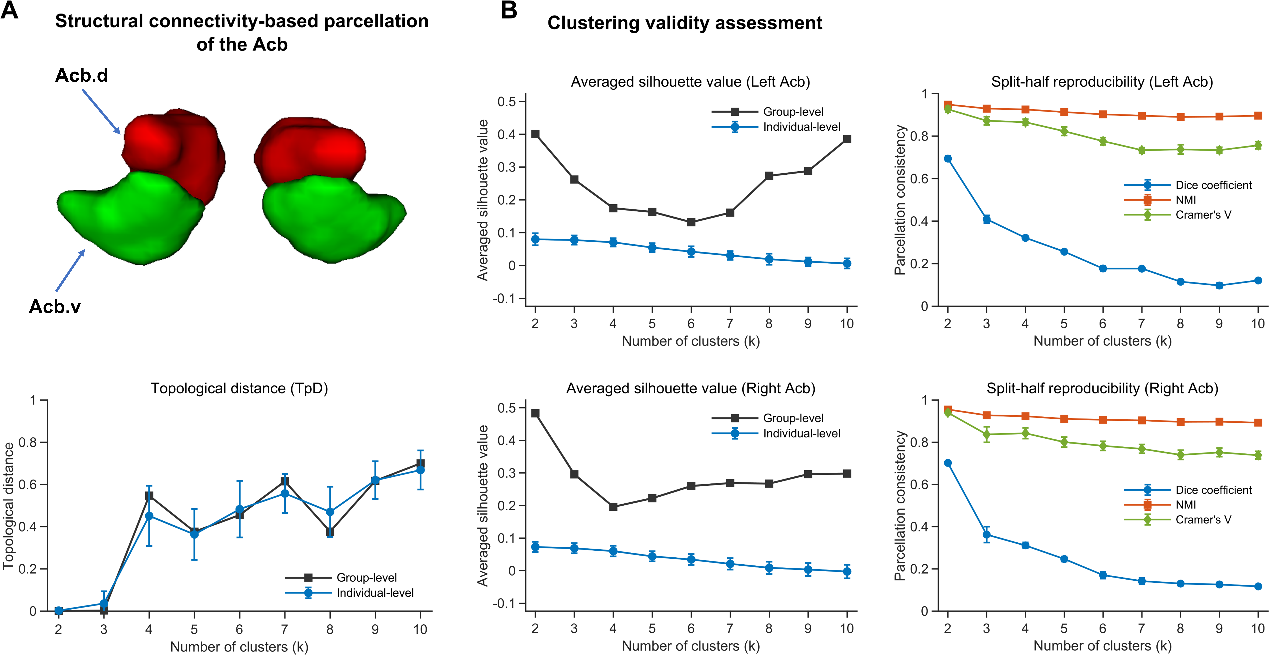

**Fig. S16** **|** Parcellation of the Accumbens nucleus (Acb). (A) Connectivity-based parcellation of the Acb. (B) Clustering validation for the parcellation of the Acb. k = 2 was chosen as the final solution.

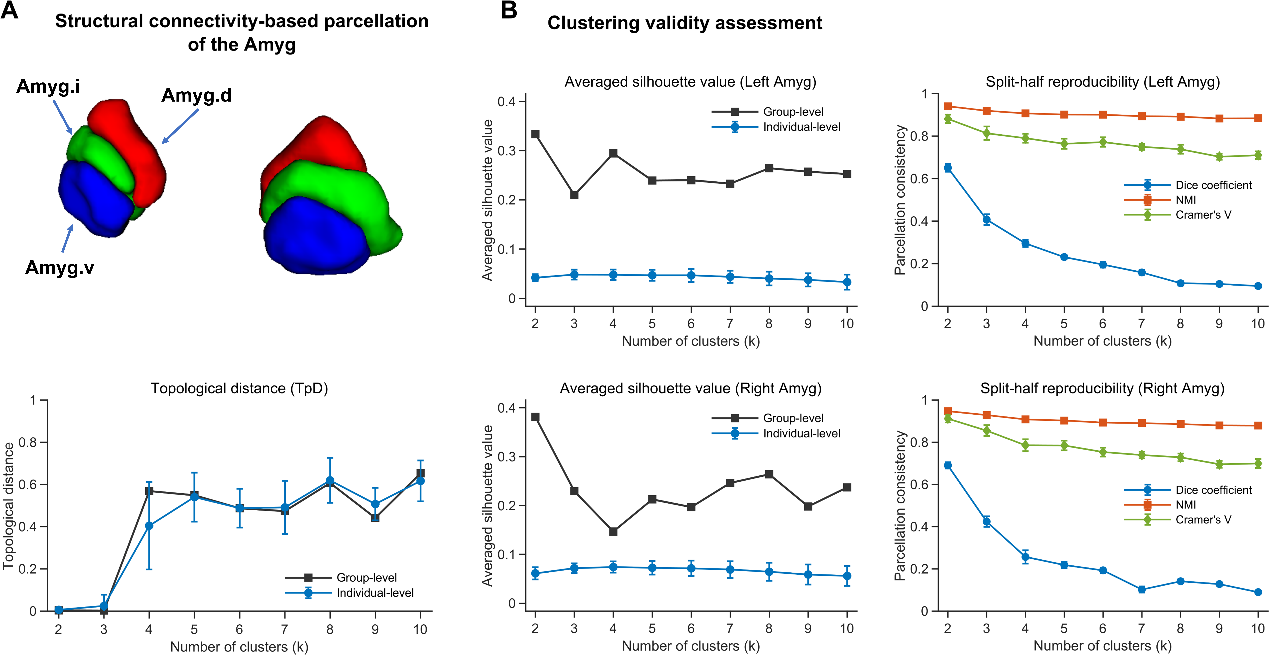

**Fig. S17** **|** Parcellation of the Amygdaloid nucleus (Amyg). (A) Connectivity-based parcellation of the Amyg. (B) Clustering validation for the parcellation of the Amyg. k = 3 was chosen as the final solution.

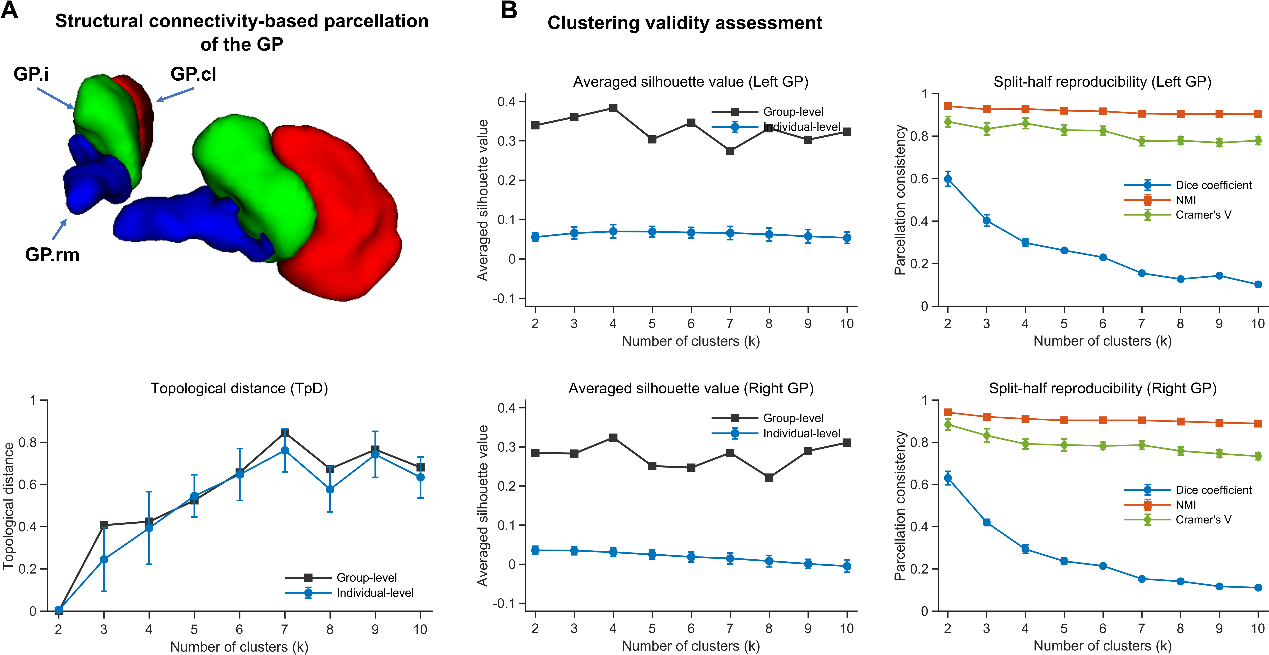

**Fig. S18** **|** Parcellation of the Globus Pallidus (GP). (A) Connectivity-based parcellation of the GP. (B) Clustering validation for the parcellation of the GP. k = 3 was chosen as the final solution.

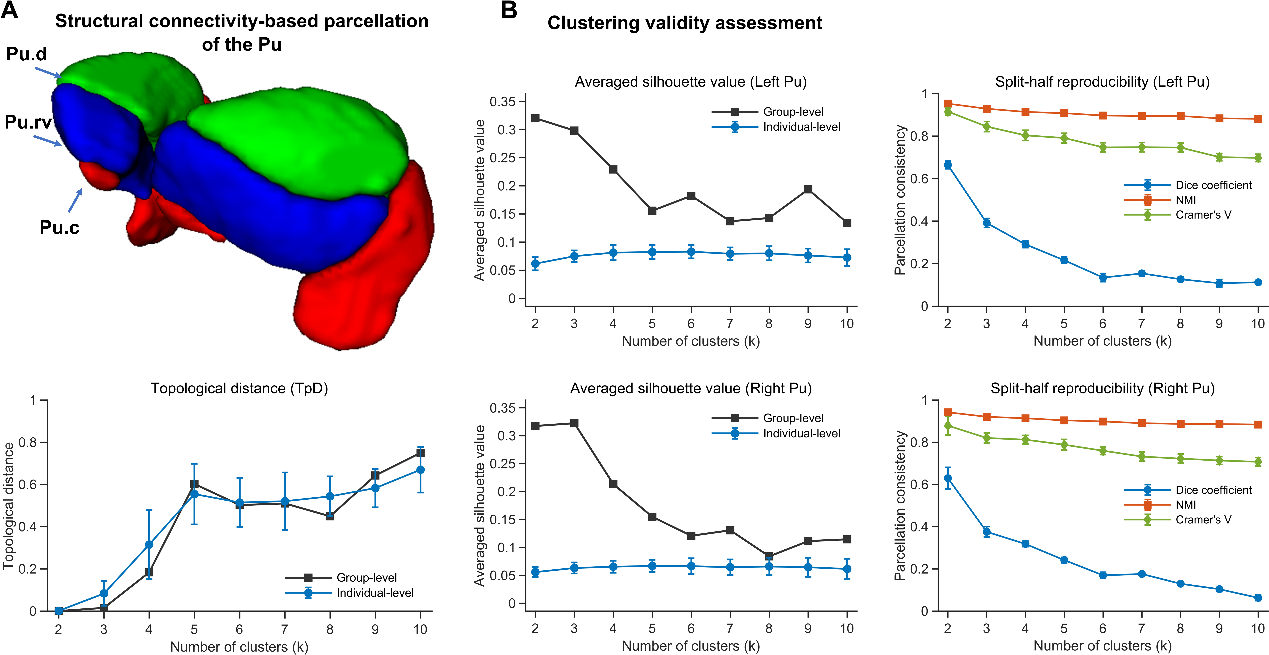

**Fig. S19** **|** Parcellation of the Putamen (Pu). (A) Connectivity-based parcellation of the Pu. (B) Clustering validation for the parcellation of the Pu. k = 3 was chosen as the final solution.

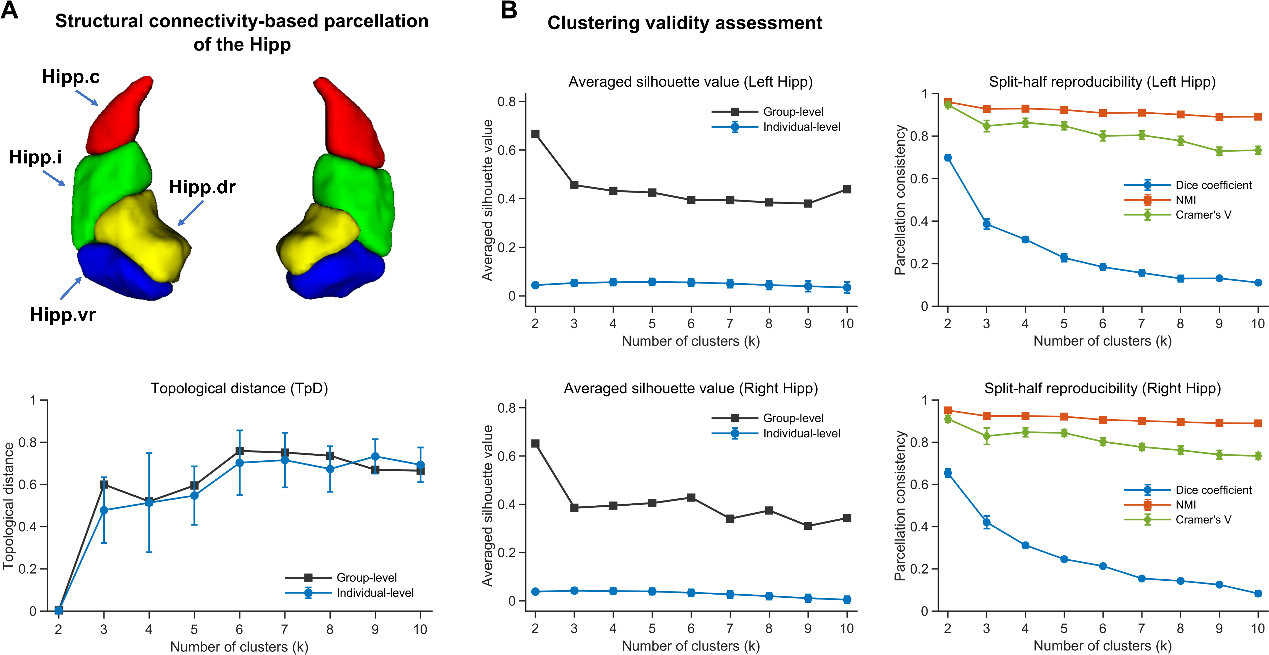

**Fig. S20** **|** Parcellation of the Hippocampus (Hipp). (A) Connectivity-based parcellation of the Hipp. (B) Clustering validation for the parcellation of the Hipp. k = 4 was chosen as the final solution.

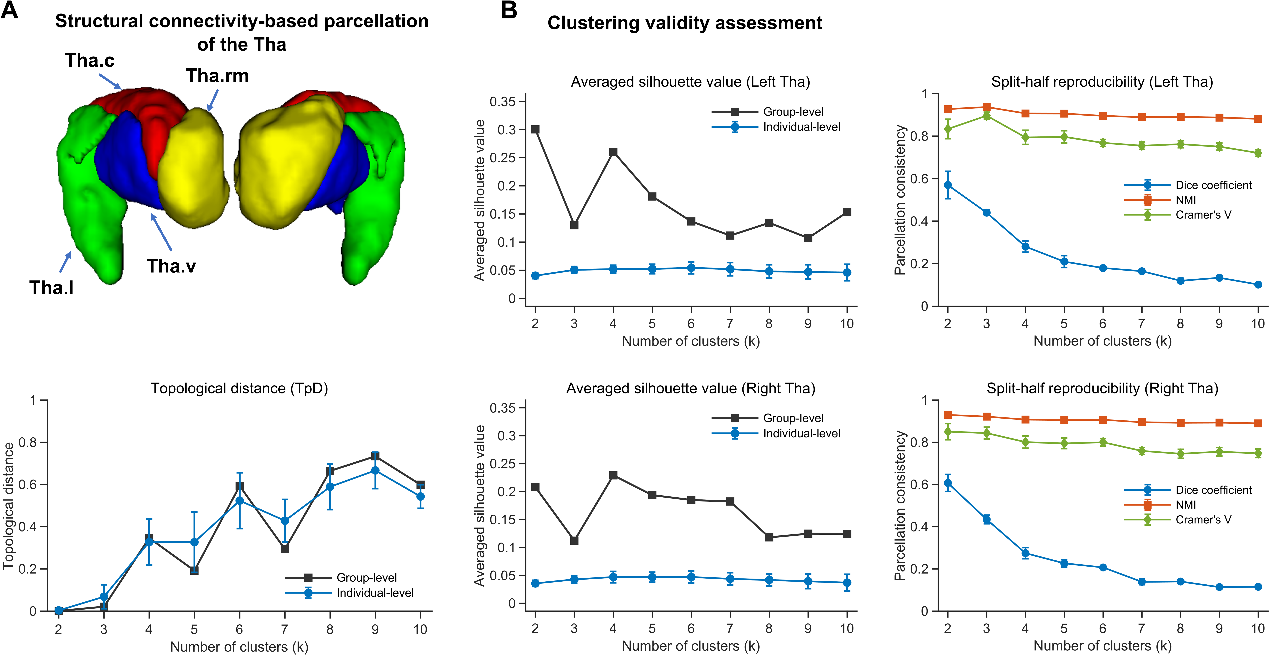

**Fig. S21** **|** Parcellation of the Thalamus (Tha). (A) Connectivity-based parcellation of the Tha. (B) Clustering validation for the parcellation of the Tha. k = 4 was chosen as the final solution.

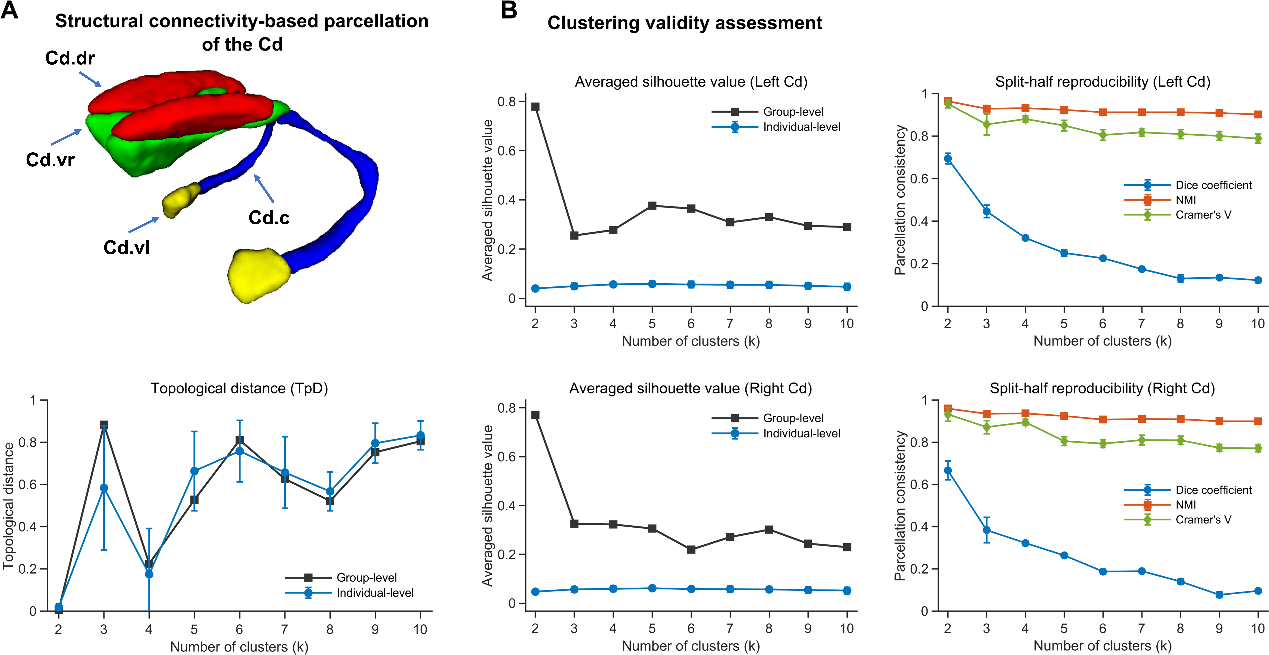

**Fig. S22** **|** Parcellation of the Caudate nucleus (Cd). (A) Connectivity-based parcellation of the Cd. (B) Clustering validation for the parcellation of the Cd. k = 4 was chosen as the final solution.

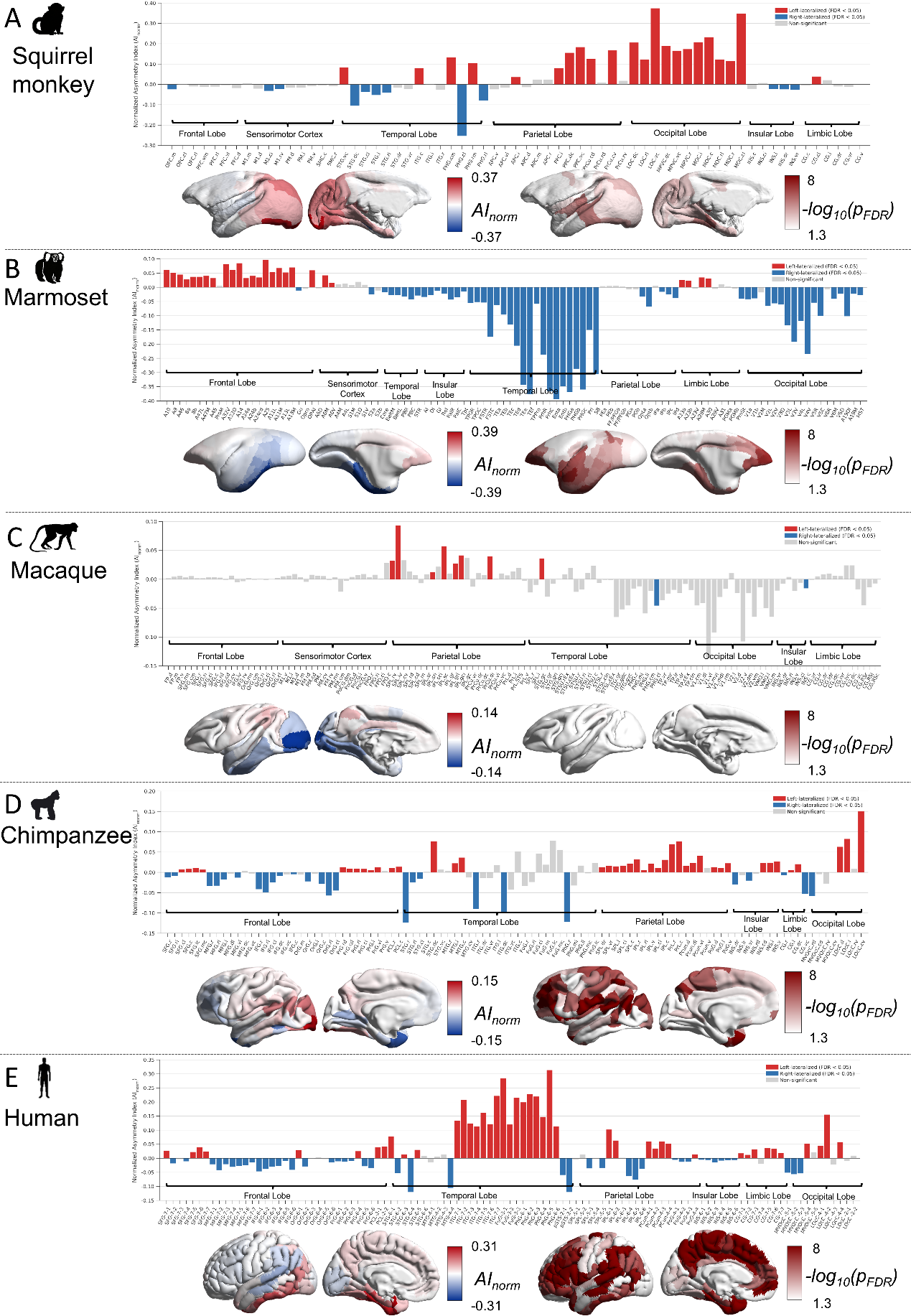

**Fig. S23** **|** Normalized regional hemispheric asymmetry of the principal structural connectivity gradient (G1) across five primate species. (A–E) Squirrel monkey, marmoset, macaque, chimpanzee, and human, respectively. Bar plots show the mean normalized asymmetry index across individuals for each cortical region. Red and blue bars indicate significant leftward and rightward asymmetry, respectively, after FDR correction, whereas grey bars indicate nonsignificant regions. The left surface maps show regional normalized AI values, and the right surface maps show *−log₁₀(p_FDR_)*. Statistical significance was defined as *p_FDR_* < 0.05.

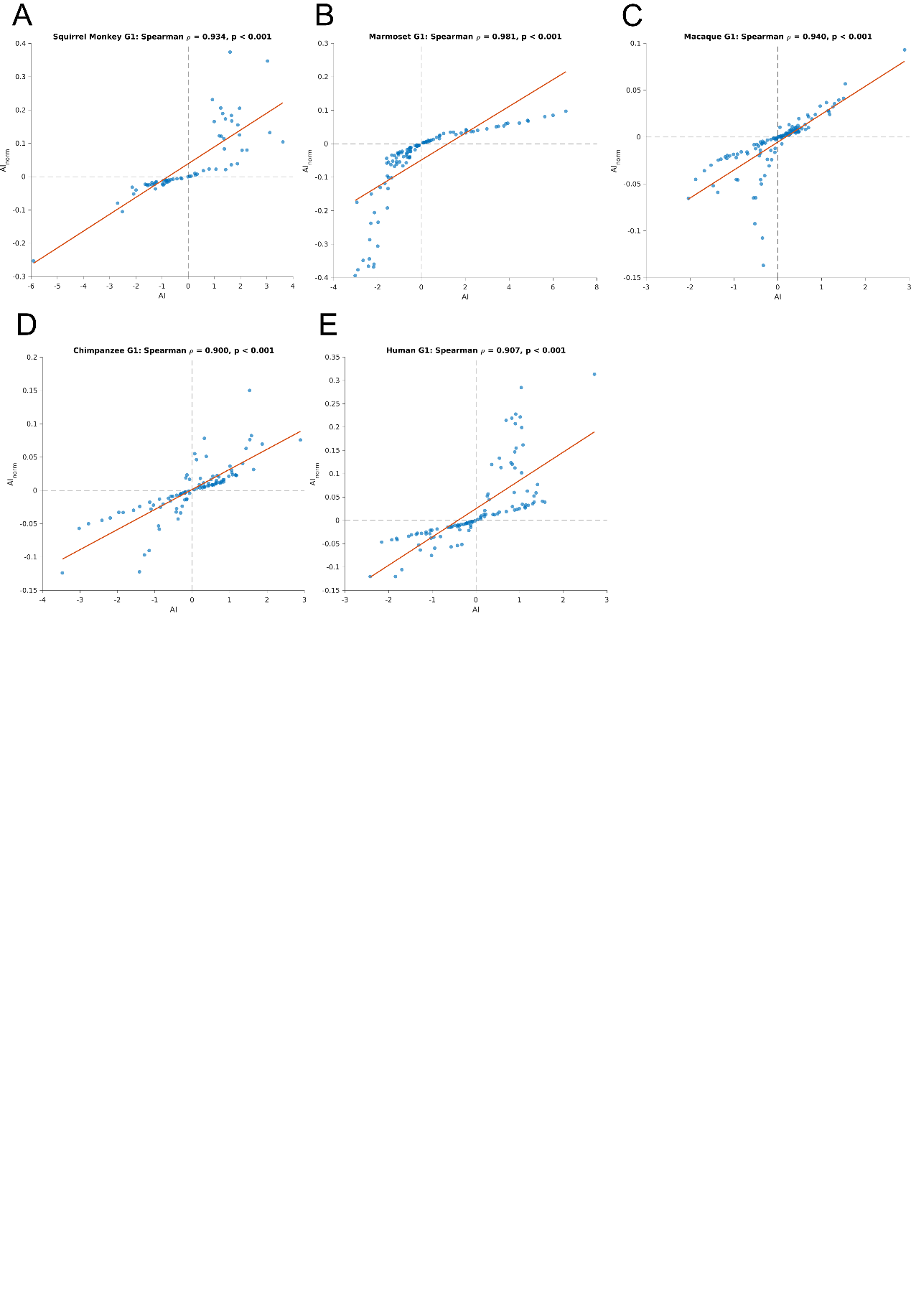

**Fig. S24** **|** Correspondence between the original and normalized asymmetry indices of the principal structural connectivity gradient (G1) across five primate species. (A-E) Correlations were calculated separately for squirrel monkeys, marmosets, macaques, chimpanzees, and humans. Each point represents one cortical region, with the original asymmetry index and normalized asymmetry index plotted along the x- and y-axes, respectively. Spearman rank correlation coefficients (*ρ*) and corresponding *p* values are reported separately for each species.

### **References**

Chen, X., Errangi, B., Li, L., Glasser, M. F., Westlye, L. T., Fjell, A. M., Walhovd, K. B., Hu, X., Herndon, J. G., Preuss, T. M., & Rilling, J. K. (2013). Brain aging in humans, chimpanzees (Pan troglodytes), and rhesus macaques (Macaca mulatta): magnetic resonance imaging studies of macro- and microstructural changes. *Neurobiology of Aging*, *34*(10), 2248–2260. <https://doi.org/https://doi.org/10.1016/j.neurobiolaging.2013.03.028>

Donahue, C. J., Glasser, M. F., Preuss, T. M., Rilling, J. K., & Van Essen, D. C. (2018). Quantitative assessment of prefrontal cortex in humans relative to nonhuman primates. *Proc Natl Acad Sci U S A*, *115*(22), E5183–E5192. <https://doi.org/10.1073/pnas.1721653115>

Fan, L., Li, H., Zhuo, J., Zhang, Y., Wang, J., Chen, L., Yang, Z., Chu, C., Xie, S., Laird, A. R., Fox, P. T., Eickhoff, S. B., Yu, C., & Jiang, T. (2016). The Human Brainnetome Atlas: A New Brain Atlas Based on Connectional Architecture. *Cereb Cortex*, *26*(8), 3508–3526. <https://doi.org/10.1093/cercor/bhw157>

Glasser, M. F., Sotiropoulos, S. N., Wilson, J. A., Coalson, T. S., Fischl, B., Andersson, J. L., Xu, J., Jbabdi, S., Webster, M., Polimeni, J. R., Van Essen, D. C., & Jenkinson, M. (2013). The minimal preprocessing pipelines for the Human Connectome Project. *Neuroimage*, *80*, 105–124. <https://doi.org/https://doi.org/10.1016/j.neuroimage.2013.04.127>

Grabner, G., Janke, A. L., Budge, M. M., Smith, D., Pruessner, J., & Collins, D. L. (2006, 2006//). Symmetric Atlasing and Model Based Segmentation: An Application to the Hippocampus in Older Adults. Medical Image Computing and Computer-Assisted Intervention – MICCAI 2006, Berlin, Heidelberg.

Jenkinson, M., Beckmann, C. F., Behrens, T. E. J., Woolrich, M. W., & Smith, S. M. (2012). FSL. *Neuroimage*, *62*(2), 782–790. <https://doi.org/https://doi.org/10.1016/j.neuroimage.2011.09.015>

Jung, B., Taylor, P. A., Seidlitz, J., Sponheim, C., Perkins, P., Ungerleider, L. G., Glen, D., & Messinger, A. (2021). A comprehensive macaque fMRI pipeline and hierarchical atlas. *Neuroimage*, *235*, 117997. <https://doi.org/10.1016/j.neuroimage.2021.117997>

Li, H., Fan, L., Zhuo, J., Wang, J., Zhang, Y., Yang, Z., & Jiang, T. (2017). ATPP: A Pipeline for Automatic Tractography-Based Brain Parcellation. *Front Neuroinform*, *11*, 35. <https://doi.org/10.3389/fninf.2017.00035>

Liu, C., Ye, F. Q., Yen, C. C., Newman, J. D., Glen, D., Leopold, D. A., & Silva, A. C. (2018). A digital 3D atlas of the marmoset brain based on multi-modal MRI. *Neuroimage*, *169*, 106–116. <https://doi.org/10.1016/j.neuroimage.2017.12.004>

Lu, Y., Cui, Y., Cao, L., Dong, Z., Cheng, L., Wu, W., Wang, C., Liu, X., Liu, Y., Zhang, B., Li, D., Zhao, B., Wang, H., Li, K., Ma, L., Shi, W., Li, W., Ma, Y., Du, Z.,…Jiang, T. (2024). Macaque Brainnetome Atlas: A multifaceted brain map with parcellation, connection, and histology. *Sci Bull (Beijing)*, *69*(14), 2241–2259. <https://doi.org/10.1016/j.scib.2024.03.031>

Orset, T., Royo, J., Santin, M. D., Pouget, P., & Thiebaut de Schotten, M. (2023). A new open, high-resolution, multishell, diffusion-weighted imaging dataset of the living squirrel monkey. *Sci Data*, *10*(1), 224. <https://doi.org/10.1038/s41597-023-02126-x>

Schilling, K. G., Gao, Y., Stepniewska, I., Wu, T. L., Wang, F., Landman, B. A., Gore, J. C., Chen, L. M., & Anderson, A. W. (2017). The VALiDATe29 MRI Based Multi-Channel Atlas of the Squirrel Monkey Brain. *Neuroinformatics*, *15*(4), 321–331. <https://doi.org/10.1007/s12021-017-9334-0>

Seidlitz, J., Sponheim, C., Glen, D., Ye, F. Q., Saleem, K. S., Leopold, D. A., Ungerleider, L., & Messinger, A. (2018). A population MRI brain template and analysis tools for the macaque. *Neuroimage*, *170*, 121–131. <https://doi.org/https://doi.org/10.1016/j.neuroimage.2017.04.063>

Shen, K., Bezgin, G., Schirner, M., Ritter, P., Everling, S., & McIntosh, A. R. (2019). A macaque connectome for large-scale network simulations in TheVirtualBrain. *Sci Data*, *6*(1), 123. <https://doi.org/10.1038/s41597-019-0129-z>

Tian, X., Chen, Y., Majka, P., Szczupak, D., Perl, Y. S., Yen, C. C., Tong, C., Feng, F., Jiang, H., Glen, D., Deco, G., Rosa, M. G. P., Silva, A. C., Liang, Z., & Liu, C. (2022). An integrated resource for functional and structural connectivity of the marmoset brain. *Nat Commun*, *13*(1), 7416. <https://doi.org/10.1038/s41467-022-35197-2>

Van Essen, D. C., Smith, S. M., Barch, D. M., Behrens, T. E., Yacoub, E., Ugurbil, K., & Consortium, W. U.-M. H. (2013). The WU-Minn Human Connectome Project: an overview. *Neuroimage*, *80*, 62–79. <https://doi.org/10.1016/j.neuroimage.2013.05.041>

Wan, B., Bayrak, S., Xu, T., Schaare, H. L., Bethlehem, R. A. I., Bernhardt, B. C., & Valk, S. L. (2022). Heritability and cross-species comparisons of human cortical functional organization asymmetry. *Elife*, *11*. <https://doi.org/10.7554/eLife.77215>

Wang, Y., Cheng, L., Li, D., Lu, Y., Wang, C., Wang, Y., Gao, C., Wang, H., Erichsen, C. T., Vanduffel, W., Hopkins, W. D., Sherwood, C. C., Jiang, T., Chu, C., & Fan, L. (2025). The Chimpanzee Brainnetome Atlas reveals distinct connectivity and gene expression profiles relative to humans. *Innovation (Camb)*, *6*(2), 100755. <https://doi.org/10.1016/j.xinn.2024.100755>
